# Time-Resolved Monitoring of mAb-Producing Chinese Hamster Ovary Cells Metabolism Using Real-Time Metabolomics

**DOI:** 10.64898/2026.12.15.774121

**Authors:** Yuandi Zhao, Bart Pander, Luke Johnston, Dirk-Jan Kleinjan, Caroline Wardrope, Jessica Maree O’Loughlin, Susan J. Rosser, Karl Burgess

## Abstract

Chinese hamster ovary (CHO) cells are the predominant host for therapeutic monoclonal antibody production, but the dynamic relationship between recombinant protein expression and cellular metabolism remains incompletely understood. Genetic instability in CHO cell line development, and a lack of high resolution, time resolved analysis represents the major bottleneck to understanding the impact of protein production on host cells. Here, we describe the engineering of a stable trastuzumab-producing CHO K1 cell line (CHO K1-HERC) using recombinase-mediated cassette exchange into a genomic landing pad and compare it with its parental cell line and, for the first time, apply flow-injection mass spectrometry-based real-time metabolomics (RTMet) to continuously monitor extracellular metabolism during batch and continuous bioreactor cultivation for more than eight days at 5-min resolution. CHO K1-HERC cells exhibit increased mitochondrial ATP production, altered nutrient utilization and intracellular metabolic profiles consistent with greater energetic and biosynthetic demand. During continuous cultivation, CHO K1-HERC cells reach high viable cell densities, and continuous measurements reveal nutrient supply–demand imbalances that are not captured by routine sampling. These results establish RTMet as a high-resolution approach for monitoring mammalian-cell bioprocesses, resolving metabolic transitions and rapid responses to feed interventions, including changes in glucose, glutamine, pyruvate, lactate and amino-acid abundance, while agreeing closely with offline nuclear magnetic resonance measurements.

## 1 Introduction

CHO (Chinese Hamster Ovary) cells are the standard host for industrial monoclonal antibody production due to their extensive characterization, well-established genetic engineering tools, robust and stable growth in large-scale intensified culture, high productivity, ability to perform human-compatible post-translational modifications, and favourable viral safety profile. However, the complex relationship between CHO cell metabolism, productivity, and product quality is still not fully understood. Moreover, industrial production would benefit from a deeper understanding of the metabolic consequences of the genetic and cellular engineering strategies as well as cultivation conditions used to generate high-producing cell lines ^1^. Metabolic engineering of CHO cells can greatly optimise cellular processes, leading to the long-term goal of creating more robust bioprocesses and higher production ^2^. Therefore, cellular engineered CHO cells have become the preferred mammalian cell model for the industrial production of therapeutic monoclonal antibodies (mAbs). However, randomly integrating multiple copies of the antibody sequence into random positions in the CHO genome increases genetic instability, making the selection process complex and poorly reproducible ^3^. Additionally, it makes assessment of the metabolic impact of antibody production challenging due to differences between the samples with respect to genomic integration sites and potential interference with chromatin structure and gene expression at the unknown integration loci ^4^. In contrast, the use of site-specific recombinases and landing pads allows the integration of targeted DNA payloads at specific genetic loci, supporting predictable and stable expression of transgenes ^5^, thus generating a metabolically stable cell line that can be used to explore protein production impact on CHO metabolism.

Furthermore, as deficiencies in specific nutrients can occur rapidly during the bioprocess, high density fed batch and continuous cultures are regularly performed in industrial settings, leading to a tendency for nutrient overfeeding during the culture process. This, in turn, results in the accumulation of compounds that might inhibit cell growth and productivity ^6^. Due to the complex, interconnected nature of the metabolome, improving the monitoring of metabolic changes in detail during CHO cell growth and production in a stable, reproducible CHO cell line is a key area of research ^7,8^.

Metabolomics is the most appropriate methodology to understand the impact of metabolic engineering and metabolic changes during the bioprocesses of CHO cells ^9^. It has been used in a wide range of applications, such as phenotyping of genetically modified cells, determination of gene function, and monitoring responses to biotic and abiotic stress ^10–12^. However, in general, analysis of metabolomic change is experimentally demanding ^13^ relying predominantly on off-line measurements ^14^. Delays between sample extraction, preparation and analysis results can make bioprocess monitoring difficult, hindering process control and productivity ^15^. While direct and indirect monitoring of nutrient levels in cultures has been successfully used to improve the cultivation processes, little research has been performed that couples broad-based metabolomic analysis with high resolution time series.

A real-time metabolomic approach has previously been demonstrated to improve the monitoring and control of bacterial metabolism ^13,16,17^. In this study, a mass spectrometry (MS) based real-time metabolomics (RTMet) approach was further developed for analysis of the metabolic processes of two CHO cell lines: 1) a baseline CHO K1 suspension cell line and 2) a novel CHO K1-HERC cell line, which is a newly engineered trastuzumab (Herceptin) producing cell line derived from CHO K1 cells. In a characterisation that was performed as a preparation of the RTMet monitored bioreactor studies the novel cell line was shown to behave quite different to its parent cell line, pointing to higher energy-demand in the metabolism potentially to accommodate the trastuzumab production. The metabolites observed with the RTMet approach were compared with previous metabolomic observations ^18,19^, off-line measurements using nuclear magnetic resonance (NMR) spectroscopy and liquid chromatography-ion mobility-mass spectrometry (LC-IM-MS) measurements. To our knowledge, this is the first high resolution time-resolved metabolic analysis of a CHO cell bioprocess system using a landing-pad based genomic integration system. This method provided greater detail in terms of both temporal resolution and the number of metabolites than any previous on-line, model-free method. The observation that a higher energy-demanding metabolic phenotype was observed in the CHO K1-HERC cells, such as rapid glutamine consumption, provides metabolic insights that may facilitate the identification of metabolic engineering targets.

## 2 Materials and methods

### 2.1 Materials

CD CHO Medium (Gibco^TM^), CD OptiCHO^TM^ Medium (Gibco^TM^), HIP CHO^TM^ Medium (Gibco^TM^), Ham’s Ham’s F-12 Nutrient Mix Medium (Gibco^TM^), Fetal Bovine Serum (Gibco^TM^), Antibiotic-Antimycotic (100×) (Gibco^TM^), Pluronic F-68 non-ionic surfactant (100×) (Gibco^TM^), Geneticin^TM^ Selective Antibiotic (G418 Sulfate, 50 mg/mL) (Gibco^TM^), puromycin (10 mg/mL) (Alfa Aesar), SimplyBlue™ SafeStain, ammonium formate, ammonium acetate, formic acid, deuterium oxide (D_2_O) and 200 mM L-glutamine (100×) (Gibco^TM^) were purchased from Thermo Fisher Scientific (Waltham, Massachusetts, USA). Phosphate buffered saline (PBS), sodium azide, Tween-20 and Tris Base were purchased form Sigma-Aldrich (Massachusetts, USA). IRDye-labelled anti-Human IgG antibody was purchased from LICORbio^TM^ (Lincoln, Nebraska, USA) and 4-15% TRIS/Glycine gel was purchased from BioRad (Hercules, USA). The CHO K1 cell line was purchased from the American Type Culture Collection (ATCC, Rotherham, UK). Optima ® LC/MS grade acetonitrile (ACN), chloroform, methanol (MeOH) and water were purchased from Fisher Scientific (Loughborough, UK).

### 2.2 Cell culture

Both cell lines, CHO K1 and CHO K1-HERC, were adapted to suspension culture using a standard adaptation protocol ^20^. Briefly, after trypsin digesting adherent cells, the cells were transferred into 90% standard serum-containing F12 culture media, supplemented with 10% CD CHO (serum-free) culture media containing 8 mM glutamine and 0.1% Pluronic F-68. When cells were retaining over 90% viability, the relative volume of CD CHO medium to F12 was iteratively increased by 10% at a time until the cells were fully adapted to 100% CD CHO (serum-free) media.

Suspension adapted cultures for both CHO K1 and CHO K1-HERC cells were inoculated into 50 mL TubeSpin bioreactors (TPP, Trasadingen, Switzerland) and cultured in 10 mL of either CD CHO medium or CD OptiCHO^TM^ medium supplemented with L-glutamine supplement (1×), Pluronic F-68 non-ionic surfactant (1×) and antibiotic-antimycotic (1×). Geneticin^TM^ selective antibiotic (final concentration of 25 µg/mL) and puromycin (final concentration of 10 µg/mL) were added to CHO K1 and CHO K1-HERC cell culture media, respectively, in preculture state but not during experimental cultivation. The cultivation was maintained under humidified 5% CO_2_ atmosphere at 37°C at 150 rpm in a shaker incubator (Thermo Fisher Scientific, Waltham, Massachusetts, USA) and cultures were sub-cultured when cells reach a cell density over 1×10^6^ cells/mL with 90% viability.

### 2.3 Cellular evaluation

Both CHO K1 and CHO K1-HERC cell cultures were evaluated on viable cell count, viability and average cell size using a Countess 3 Automated Cell Counter (Thermo Fischer Scientific, Waltham, Massachusetts, USA) according to provided protocol (Revision E.0, 2023). Total live cell volume (µm^3^/mL) was calculated by assuming the cells were spheres and applying the calculation using an in-house Python script (GitHub) that transforms the data of multiple counts readings into one file. The experiments were performed in triplicate.

The real-time adenosine triphosphate (ATP) rate and Mito Fuel Flex test of both CHO K1 and CHO K1-HERC were performed using Agilent Seahorse XF kits 103592-100 and 103260-100 (Agilent Technologies, Santa Clara, USA), respectively. For these measurements, the cell concentration was 5×10^4^ cells per well. Each experiment was tested in parallel 6 times. The assays were performed as per the provided protocols.

### 2.5 SDS-PAGE gel for the detection of monoclonal antibody producing

The mAb, trastuzumab, produced by CHO K1-HERC cells was detected via Western blot. The culture media were collected after 72 h culture of both CHO K1-HERC adherent and suspension cells. The samples (15 µL) were mixed with 5 µL 4× sample buffer, heated at 100 °C for five minutes and spun down for analysis. Added 12 µL of each sample into the wells of a 4-15% TRIS/Glycine gel and then run at 150 V. Western blotting was done by transferring from gel to 0.45 µm nitrocellulose membrane, which was first soaked in transfer buffer (48mM Tris, 39mM glycine and 20% methanol), using a Trans-Blot^®^SD semi-dry electrophoretic transfer cell (BioRad, Hercules, USA). Transfer was run for 30 minutes at 10 V, and then the membrane was removed and blocked in PBS (0.1% tween-20) and 5% skimmed milk for 1 hour at room temperature. Anti-Human IgG antibody was diluted in PBS at the ration of 1:10,000 and added to the membrane, incubated for 1 h at room temperature in the dark. After incubation, the membrane was washed 5 min with PBS (0.1% tween-20) for 3 times. The blot was then scanned using the Odyssey Clx near-infrared digital imager (LICORbio^TM^, Lincoln, Nebraska, USA). SDS-PAGE gel and SimplyBlue™ SafeStain were subsequently used to confirm the trastuzumab production in following cultivations.

### 2.6 Metabolomic profiling

The metabolites of both CHO K1 and CHO K1-HERC cells cultured in TubeSpin bioreactor were measured with MS and ^1^H NMR at different time points (0 h, 24 h, 48 h and 72 h).

The offline MS metabolomic analysis was performed as described before ^21^. Briefly, each sample was mixed with 500 µL cold mixture of solvents (chloroform: MeOH: water (CMW) = 1:3:1) and incubated for 1 h at 4 ℃ with continuous shaking. After metabolites extraction, the samples were centrifuged at 1.37×10^4^ g for 10 min at 4 ℃, the supernatant was transferred to new tubes and stored at –80 ℃ until MS metabolomics analysis.

The metabolomics analysis was performed on Agilent 1290 Infinity II series UHPLC system hyphenated with an Agilent 6560 Ion Mobility Q-ToF with a Dual Agilent Jet Stream Electron Ionization source (Agilent Technologies, Santa Clara, USA). Samples were separated on an InfinityLab Poroshell 120 HILIC-Z, 2.1 mm × 50 mm, 2.7 mm UHPLC column (Agilent Technologies 689,775–924) coupled to an InfinityLab Poroshell 120 HILIC-Z, 3.0 mm × 2.7 mm UHPLC guard column (Agilent Technologies 823,750–948). The column was kept at a constant temperature of 30 ℃. Chromatographic method consisted of 3.5 min gradient elution of solvent A (10 mM ammonium formate in water with 0.1% formic acid, pH 3 for analysis in positive ionization mode and 10 mM ammonium acetate in water, pH 9 for analysis in negative ionization mode) and solvent B (ACN). The solvent gradient for both modes consisted of 93% solvent B at the start of the run, reduced to 80% in 1.8 min, and further to 70% in 0.2 min, where it was maintained for 0.3 min. Subsequently, the column was returned to the initial condition of 93% solvent B at 2.35 min and maintained until 3.5 min. The column was kept at a constant temperature of 30 ℃, mobile phase had a constant flow rate of 800 µL/min, and 1 µL of sample was injected for each run.

MS data were acquired in a scan window where the mass-to charge ratio (*m/z*) was set from 50 to 1700, with an acquisition rate of 0.8 scans/s for both ionization modes. The nebulizer pressure was set to 60 psi, gas temperature to 225 ℃, and drying gas (N_2_) flow rate to 13 L/min. Sheath gas was set to 340 ℃ with a flow rate of 12 L/min, and the instrument was operated at a capillary voltage of 3 kV, nozzle voltage of 200 V, fragmentor voltage of 395 V, and octupole voltage of 750 V. The MS data were analysed as protocol using PNNL PreProcessor v2020 (Battelle Memorial Institute, Ohio, USA), IM-MS Browser 10.0 and Mass Profiler 10.0.2.202 (Agilent Technologies). The measured data was further processed via MetaboAnalyst 6.0 (https://www.metaboanalyst.ca/) and Python 3.13.5 (GitHub). The metabolic pathway was analysed via iPath 3 (https://pathways.embl.de/).

For the ^1^H NMR measurement, the samples were collected after 48 h of cell growth. After centrifugating down the cell, the supernatants were filtered with 3 kDa centrifugal filter (Amicon^®^, Sigma-Aldrich, Massachusetts, USA) in a 4 °C centrifuge at 1.38×10^4^ g for 90 minutes. Transferred 500 μL filtered sample to a new tube and mixed with Chenomx internal standard solution (0.5 mM DSS-d6 dissolved in D_2_O and 0.1× sodium azide) in a 10:1 ratio to achieve a final volume of 600 µL, which was vortexed to ensure uniform mixing. The mixture was transferred into 5 mm glass NMR tubes and stored at 4 °C before ^1^H NMR data acquisition.

The metabolites were identified via 600 MHz Bruker AVANCE IIID 4-channel instrument using the standard Chenomx proton NMR pulse programme ^22^ with a modified pre-saturation delay of 3 seconds. CD CHO medium was measured as background control. The ^1^H NMR data and spectra were processed with Chenomx NMR Suite 9.01 (Chenomx Inc, Edmonton, Canada) and shown in supplementary (**Table S1** and **Fig. S1**).

### 2.7 Bioreactor cultivation of CHO cells

The batch culture using both CHO K1 and CHO K1-HERC cells and the continuous culture using CHO K1-HERC cells were carried out in a 1 L vessel bioreactor (Applikon, Delft, the Netherlands) controlled by Electrolab FerMac 320 (Tewkesbury, Gloucestershire, UK). The bioreactor was equipped with pH and dissolved oxygen (DO) probes (Broadley-James Ltd., Bedford, UK). Before cultivation, the bioreactor was filled with half of its total volume of distilled water and autoclaved at 121°C cycle. The water was replaced with filter sterilised culture medium in a biological safety cabinet.

Gas lines, including CO_2_, O_2_, N_2_ and air, were connected to the bioreactor controllers and regulated by the rotameters connected to bioreactor controller. Air was introduced at a constant flow rate of 10% reactor volume per minute (VVM), N_2_ and O_2_ were added to control DO between 40% and 75%. CO_2_ and 0.5 M sodium bicarbonate were used for pH control, and the stirring speed was kept constant at 200 rpm. The pH probe was calibrated prior to autoclaving and followed by a post autoclave drift correction if needed. The system was prepped and left to equilibrate for a minimum of 4 h before DO probe calibration. After the system is stable, the bioreactor is ready for cellular inoculation. All ports open to liquid or air were fitted were fitted with 0.2 μm filter barriers, excluding the inoculation port that was fitted with a MicroCNX™ Aseptic micro connector and tube clamps (CPC Biotech, Roseville, USA). Initially, no additional glutamine beyond the remnant in the inoculum was added in the medium for CHO K1-HERC cultures. Three 1 mL samples were taken twice a day for cell density, viability, cell size, off-line metabolomics, and offline glucose detection using GlucCell device (Esco Bioengineering, South Yorkshire, UK). Before inoculation, the blank medium was taken and analysed as time 0. After inoculation, the samples were collected to monitor the cell viability and for further measurements. The samples were taken and rapidly separated into cell pellet and spent medium through centrifugation at 1.37×10^4^ g (4 °C) and rapidly frozen at −80 °C. Metabolomic profiling and data processing were performed under the same conditions as mentioned previously.

### 2.8 Real-time metabolomic monitoring

The Electrolab FerMac 320 bioreactor was connected to a TSQ Quantiva Triple-Stage Quadrupole mass spectrometer (Thermo Fisher Scientific, Waltham, Massachusetts, USA). The connection was set as described before ^17^. For the RTMet sampling, a return sample loop was equipped for batch culture, with which the culture medium will be returned to the bioreactor (**Fig. S2a**), while for the continuous culture, the extracellular samples were collected instead of returning to the bioreactor (**Fig. S2b**). The culture medium was measured via MS every 5 min for 8 days. The results were filtered, analysed, visualised using an inhouse python script (GitHub).

## 3 Results and discussion

In this study, a landing pad construct was inserted into the CHO K1 baseline cell chassis and used for integration of a construct for the expression of the mAb trastuzumab (Herceptin). The resulting CHO K1-HERC was compared to the baseline CHO K1. Both CHO K1 and CHO K1-HERC cells were evaluated on their viable cell count, viability and metabolism in TubeSpin culture. Metabolites were identified via LC-IM-MS and ^1^H NMR. Furthermore, an MS-based RTMet approach was applied to continuously monitor the metabolism of these two cells at 1L scale in a bioreactor platform.

### 3.1. Creation of a suspension CHO K1 trastuzumab producer cell line

While growing as adherent cells, a Tol2 transposon engineered to contain a landing pad (**Fig. 1a**) was inserted into the CHO K1 cell line via co-transfection with a Tol2 transposase expressing plasmid at low concentration ^23^, followed by geneticin selection. The landing pad design harbours multiple recombinase (attB) sites and contains a NeoR selection gene. Notably it also contains a green fluorescent protein (GFP) marker gene located between heterotypic phiC31 attB recombinase sites, which are flanked by two double cHS4 (hypersensitive site 4 of the chicken beta-globin locus) insulator sequences. From the geneticin resistant cell pool a strongly GFP expressing clone (B4) was isolated.

**Figure 1.**
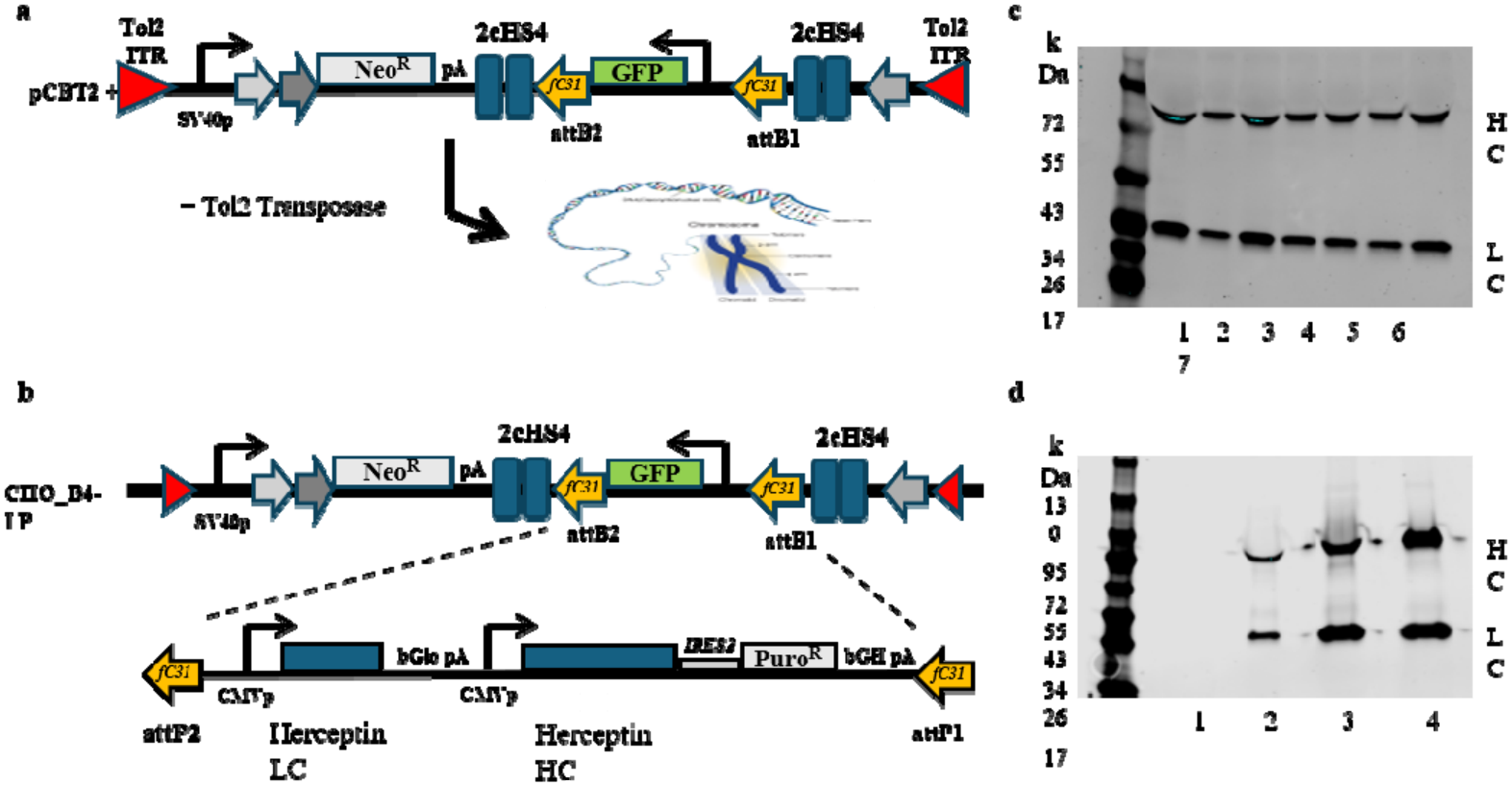
Creation of CHO K1 trastuzumab expressing suspension cell line. (**a**) Design of the CHO K1-GFP landing pad system. The landing pad construct was designed as a transposon with Tol2 inverted terminal repeats (T2-ITRs) and has a Neomycin resistance gene driven by the SV40 promoter. A recombination cassette with heterotypic phiC31 attB sites and containing a GFP reporter gene is flanked by double cHS4 insulator sequences. The construct was integrated into the CHO genome using Tol2 transposition. (**b**) trastuzumab producer cell clones were created by recombinase mediated cassette exchange (RMCE) between the phiC31 attB sites flanked GFP cassette and the trastuzumab donor cassette flanked by corresponding attP sites and containing the puromycin gene for selection. (**c**) Western blot analysis showed consistent, strong trastuzumab expression in all RMCE derived clones: 1. Clone 2 (C2), 2. Clone 3, 3. Clone 4, 4. Clone 3, 5. Clone 6, 6. Clone 7 and 7. Clone 8. (**d**) Strong expression was maintained during adaptation of clone C2 to suspension culture conditions: 1. CHO K1 cells, 2. CHO K1-HERC adherent cells, 3. CHO K1-HERC with 50% serum-free suspension and 4. CHO K1-HERC with 100% serum-free suspension.

A donor construct with corresponding phiC31 attP sites flanking the genes for trastuzumab heavy and light chains, as well as a puromycin selection cassette was recombined into the landing pad by recombinase mediated cassette exchange (RMCE) using co-transfection with a phiC31 recombinase expression plasmid, thus replacing GFP with the trastuzumab antibody heavy and light chain genes (**Fig. 1b**). From the resulting puromycin resistant clone pool, non-fluorescing clones were selected and assayed for trastuzumab expression by Western blot (**Fig. 1c**). Both heavy chain (HC) and light chain (LC) were observed, revealing consistent strong expression in all clones tested as expected for landing pad insertions. Clone 2 was selected for adaptation to suspension culture (**Fig. 1d**).

### 3.2 Comparison of CHO K1 and CHO K1-HERC cell lines in TubeSpin bioreactors

To find the optimal culture conditions for further continuous stirred tank bioreactor (CSTR) cultivation, the viable cell count, viability, average cell size and total live cell volume (µm^3^/mL) of CHO K1 and CHO K1-HERC cells were measured during cultivation in both CD CHO and CD OptiCHO^TM^ media. Both cell lines grew well in these media, but the CHO K1 cell line outperformed the CHO K1-HERC in terms of growth rate, viability and final cell concentrations in both media (**Fig. 2a – d** and **Fig. S3**). CD CHO media was therefore chosen for further experimentation.

**Figure 2.**
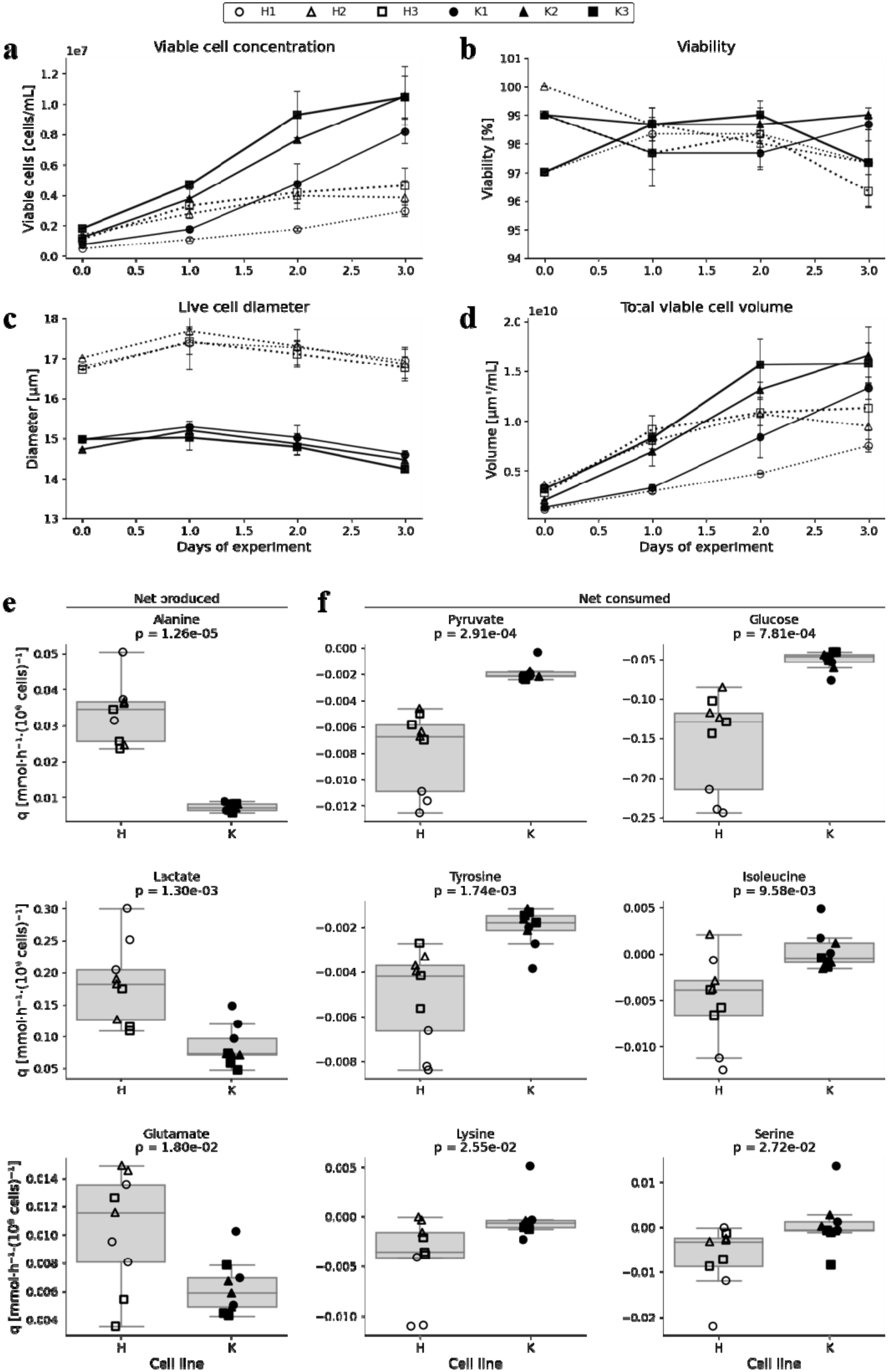
Comparison of growth characteristics and extracellular metabolite consumption and production in CHO K1 (K) and CHO K1-HERC (H) cells. Viable cell count (**a**), viability (**b**) average cell size (**c**), and total live cell (**d**) were measured using both CHO K1 (K, solid line) and CHO K1-HERC (H, dotted line) cell lines grown in CD CHO medium. Each inoculation condition was performed in triplicate at different inoculum concentrations (H1: 0.47 × 10⁶ cells/mL, H2: 1.14 × 10⁶ cells/mL, H3: 1.39 × 10⁶ cells/mL, K1: 0.75 × 10⁶ cells/mL, K2: 1.06 × 10⁶ cells/mL, K3: 1.06 × 10⁶ cells/mL). Net production (**e**), including alanine, glutamate and lactate, and net consumption (**f**), including pyruvate, glucose, tyrosine, isoleucine, lysine and serine, of metabolites in CHO K1 and CHO K1-HERC cells were determined by ^1^H NMR analysis of the spent medium collected at 48 h after inoculation. Error bars refer to the standard error of the mean in all panels.

Morphological differences between the cell lines were observed via bright-field microscopy. The average cell size of CHO K1-HERC cells (17 µm) remained consistently larger throughout all cultivation stages compared with CHO K1 cells (15 µm). (**Fig. 2c** and **Fig. S4a** and **b**). Another difference between the two cell lines was revealed by Seahorse XF analysis (**Fig. S5** – **S7**) which showed that CHO K1-HERC cells exhibited 2.87 times higher mitoATP production rate compared with that in CHO K1 cells. This indicates ATP production through oxidative phosphorylation was considerably higher in CHO K1-HERC cells. This increased ATP production may be required to support the higher protein production rate of CHO K1-HERC cells, and the associated increase in ATP demand is likely to have considerable effects on broader cellular metabolism ^24,25^.

The difference in cell size means that comparisons of growth and metabolism on a per-cell basis could be considerably affected by differences in cell size and total metabolically active cell volume. We therefore performed a growth experiment in TubeSpin reactors with CD CHO with three different inoculation concentrations so that selected replicate cultures of the two cell lines had either similar initial cell numbers or similar total cell volumes. The estimated mean specific growth rates from this experiment are summarized in **Table S2.** These reveal similar growth rates on the first day of growth expressed either per cell or per unit of total cell volume. During the second day, growth rates decreased for both cell lines, but this decrease was much more pronounced for CHO K1-HERC cells and was followed by an earlier cessation of growth than in CHO K1 cells. The maximum viable cell concentration (VCC) was also substantially higher in CHO K1 (1×10^7^ cells/mL) cell line compared to CHO K1-HERC (0.3×10^7^ cells/mL) (**Fig. 2a** and **Table S2**). Although the difference in endpoint values was less pronounced when expressed in terms of total cell volume than when expressed as VCC, CHO K1 still outperformed CHO K1-HERC according to both measures.

The metabolites of both CHO K1 and CHO K1-HERC cells cultured in TubeSpin bioreactor were measured via MS and ^1^H NMR. The metabolites identified via ^1^H NMR are listed in **Table S1** and shown as **Fig. S1i** – **z**. Extracellular metabolite concentrations were measured via NMR around 48 h. NMR metabolite measurements are expressed here as specific rates, calculated from the change in concentration between the initial medium and the spent medium over 48 h, normalised per 10⁹ viable cells and per hour. Significant differences (*p* < 0.05) were observed in net production for alanine, lactate and glutamate (**Fig. 2e**) and net consumption for pyruvate, glucose, tyrosine, isoleucine, lysine and serine (**Fig. 2f**) of CHO K1 and CHO K1-HERC cells. For all metabolites the specific production and specific consumption was higher for the CHO K1-HERC. Acetate, aspartate, choline, leucine, methionine, phenylalanine, proline, threonine, tryptophan or valine were also consistently measured using ^1^H NMR but significant differences in specific rates were found for these (**Fig. S8**). Considering the size difference in CHO K1 and CHO K1-HERC cells, the effect of normalising ^1^H NMR measurements to cell count and total cell volume were explored. Differences expressed as estimated rates in terms of *concentration difference per hour per cell number* are larger than those rates expressed in terms of *volume*, however, all except for glutamine remain significantly different at a p-value of 0.05 (**Fig. S9**).

ANOVA analysis indicates that the metabolic differences between the experimental groups (K1, K2, K3, H1, H2, H3) are primarily determined by cell line, although initial cell density also had a significant but smaller effect on certain metabolites. Significant interaction between the two factors (cell line and initial cell density) was found for pyruvate and glucose, but not for alanine. The difference in alanine metabolism therefore appeared to be primarily attributable to the cell line (**Fig. S10**).

LC-IM-MS analysis of cell pellets collected from the two cell lines during the growth experiment revealed distinct metabolic profiles between the cell lines (**Fig. 3a – d**). The result highlighted potential difference in energy metabolism, where metabolites such as gluconate, glucuronate ^26^ and adipate ^27^ were found to be more prevalent in CHO K1-HERC cells (**Fig. 3f**). Other features enriched in CHO K1-HERC are 5-oxoproline, S-hexyl-glutathione, and 1,2-dilauroyl-sn-glycero-3-phosphocholine which all together seem to point to higher oxidative stress in this cell line, which in turn might explain their relatively lower viability ^28^. This is highlighted by the fact that in the CHO K1 cells some of the enriched metabolites such as UDP-glucose N-acetyl glycine dihydrobiopterin indicate healthy cells in a low stress state.

**Figure 3.**
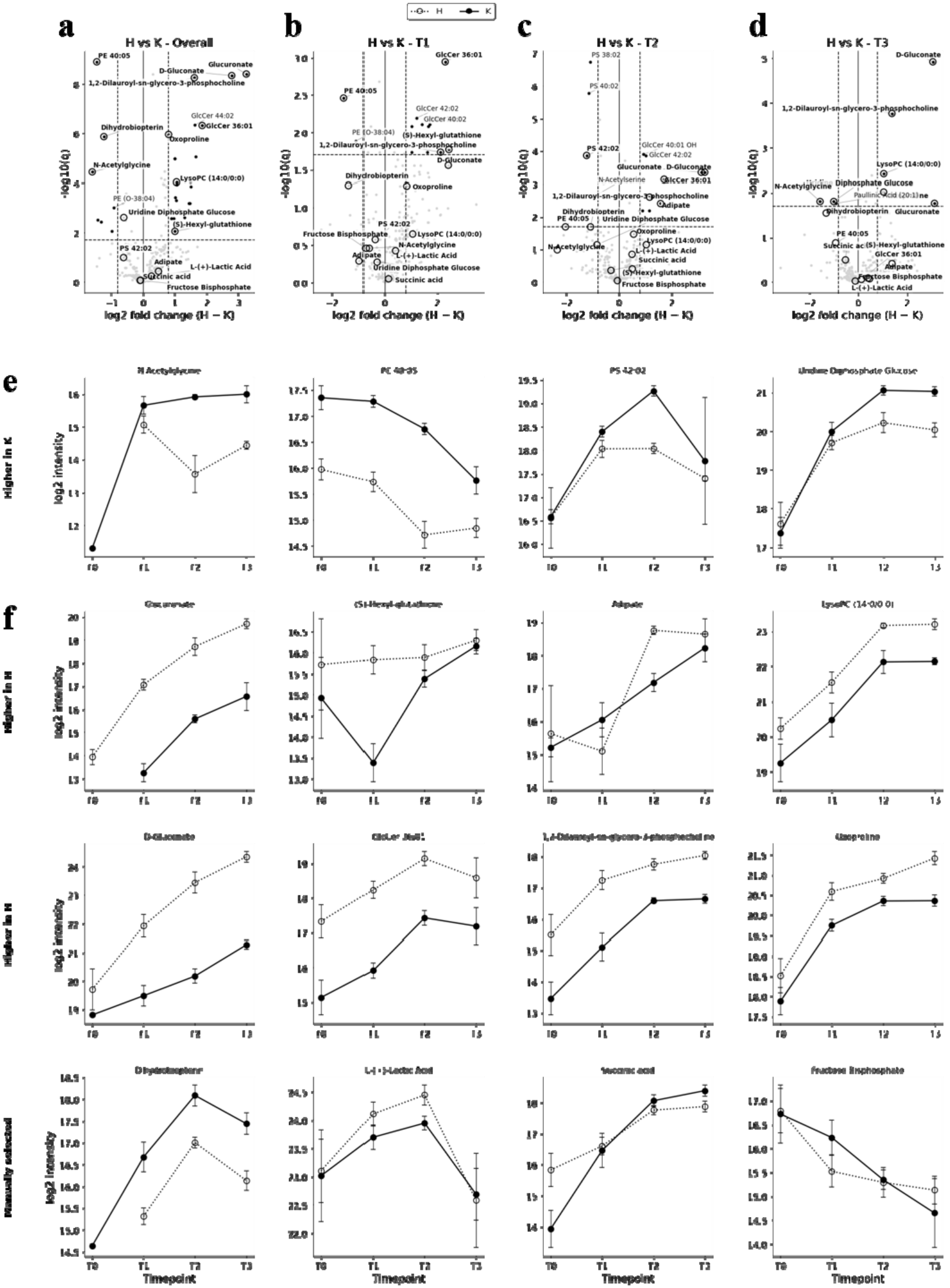
Differential metabolite abundances and dynamic time course plots of selected metabolites metabolite derived from untargeted metabolomics of cell pellets of the spin tube experiments. Volcano plots (**a** – **d**) depict differential metabolite abundance between the compared cell culture conditions, with the x-axis representing log_2_-fold change and the y-axis −log_10_ (q-value). The top-left plot (**a**) shows the analysis performed on a composite dataset of all three sampling time points, while the other volcano plots (**b** – **d**) show analyses of the individual time points (T1 = 24 h, T2 = 48 h, T3 = 72 h). Metabolites exceeding the predefined significance and fold-change thresholds are shown in black, whereas those below either threshold are shown in grey. Metabolites of particular interest are labelled and highlighted by circles. This selection was either algorithmically based on significant differences between the cell lines in the composite or individual time points or manually selected because of biological relevance. The dynamic changes of the most abundant metabolites in CHO K1 cells are depicted in row (**e**) and those of CHO K1-HERC cells in rows (**f**), where those of further biological relevance are shown in the bottom row (**g**). The annotations are biologically plausible, including nucleotide sugars, phospholipids, sphingolipids, organic acids, glutathione-related compounds, central-carbon-metabolism intermediates and membrane-associated lipid features. However, library-based annotations should be interpreted cautiously, as they have not been confirmed by targeted MS/MS or authentic standards.

Further overall pathway analysis (**Fig. 4**) showed that CHO K1-HERC cells showed higher metabolic bioactivity in arginine biosynthesis, which can increase protein synthesis and reduce protein degradation through the activation of the mTOR cell signalling pathway ^29^. In addition, alanine, aspartate, glutamate and glutamine metabolism was more strongly represented in CHO K1-HERC cells, consistent with increased demand on central carbon, energy and amino acid metabolism associated with recombinant protein production suggesting increased mitochondrial activity and energy metabolism ^30,31^. Therefore, the pathway analysis indicated that, as expected, during mAb production cell lines trend to consume more energy compared to non-producing cell lines. Moreover, the high abundance of phosphatidylethanolamine observed in CHO K1 cells was associated with phospholipase D, an enzyme involved in glycerophospholipid metabolism ^32^. While arginine biosynthesis and pyruvate metabolism were found in CHO K1-HERC cells, as abundant succinic acid ^29^ and lactic acid ^33^ were found in ^1^H NMR metabolic data, respectively.

**Figure 4.**
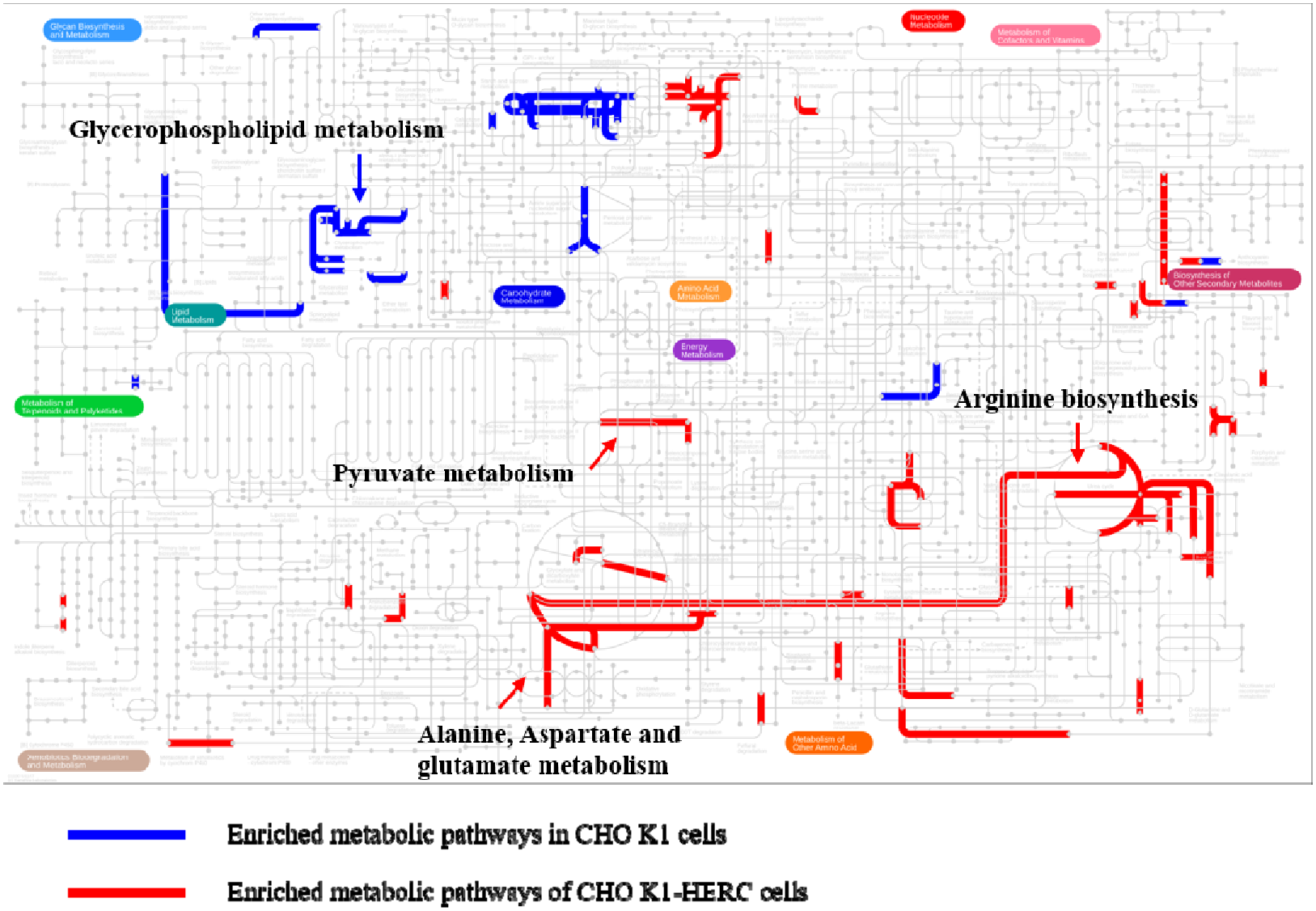
Differential metabolite sets enrichment analysis comparing CHO K1 and CHO K1-HERC cells based on metabolomic profiling. Pathways shown in blue were more strongly enriched in CHO K1 cells, whereas pathways shown in red were more strongly enriched in CHO K1-HERC cells. Glycerophospholipid metabolism was associated with metabolites enriched in CHO K1 cells, including phosphatidylethanolamine. While arginine biosynthesis and pyruvate metabolism were associated with metabolites enriched in CHO K1-HERC cells, including succinate and lactate. These results demonstrate distinct metabolic phenotypes between the parental and recombinant cell lines.

### 3.3 RTMet monitoring of CHO K1-HERC cells

RTMet has previously been applied to the analysis of bacterial bioprocesses ^16,17^ providing direct monitoring of compounds of interest. Here, the same approach was applied to (fed-)batch and continuous bioreactor cultivations of CHO K1 and CHO K1-HERC cells. Although implementation was more challenging than for bacterial cultures, primarily due to the extended cultivation duration and increased contamination risk, continuous MS monitoring was successfully maintained at 5 min intervals for more than 8 days. This provided a wealth of real-time information on culture metabolism, particularly when compared with the limited set of continuously recorded process parameters in most standard bioprocesses, such as DO and pH that were also were monitored in real-time.

One particular result worth mentioning was the detection of bacterial contamination via RTMet in one of our runs (data not shown) by unusual rapid changes in pyruvate, erythrose-4-phosphate and lactate levels prior to inoculum. The contaminant was later identified as *Bacillus cereus* by 16s rRNA sequencing (data not shown). This allowed us to cancel the run without sacrificing our CHO inoculum and restart. Although we successfully took all necessary measures to prevent further contaminations and thus did not replicate this result, it indicates a particular potential important use of RTMet for use industrially in the identification of contamination and other potential process problems.

#### 3.3.1 RTMet analysis of batch cultures

Batch bioreactor cultivations of both CHO K1 and CHO K1-HERC cells were monitored using our RTMet system for approximately 8 days (**Fig. S11** and **S12**, respectively). In our first run of a CHO K1 cultivation we monitored glucose consumption and observed the well-established CHO cell metabolic shift from net lactate production to net lactate consumption in the culture medium amongst patterns in other metabolites.

To test the capabilities of our system to monitor rapid changes, we initially did not add glutamine to the medium in the following CHO K1-HERC bioprocess, although some was supplied by the inoculum. The spike caused by a bolus addition of 10 mL 200 mM glutamine around is clearly visible in the results as well as the subsequent effects in other extracellular metabolites, such as a rapid consumption of the added glutamine, a temporary increase in histidine and arginine (**Fig. S12**), followed later by production of alanine, lactate, pyruvate, succinate and malate, while the consumption of other amino acids such as tyrosine, isoleucine and proline continued at a steady rate, more or less unaffected by this glutamine spike. Prior to this glutamine bolus addition, a rapid consumption of pyruvate was observed, indicating that at this stage, pyruvate might be the main precursor of the TCA cycle due to the initial absence of L-glutamine. Similar metabolic shifts have been found in other high producer clone CHO cell lines ^34^, especially in the exponential phase, where pyruvate from medium serves as an additional carbon source ^33,35^. Pyruvate usage by the TCA cycle instead of lactate production has also been found to be more important in low glutamine medium cultures ^36^.

#### 3.3.2 RTMet continuous culture

Our main experiment applying RTMet monitoring of CHO bioprocesses was a continuous culture instead of a batch culture. In this process different feed media were fed in continuously and spent medium continuously removed with an average rate of 300 mL per day (∼1/3 of a reactor volume) through the fitted filter probe which protects the RTMet system and retains the cells in the culture (**Fig. 5** and **Fig. S2**). Continuous cultures permit much higher cell densities, thus the coupled mAb productivities are considerably higher and industry is increasingly employing this strategy. However, the combination of higher cell densities and the continuous feed and medium removal create a much more complex type of cultivation in which under supply of nutrients as well as accumulation of inhibiting metabolites need to be carefully controlled ^37^.

**Figure 5.**
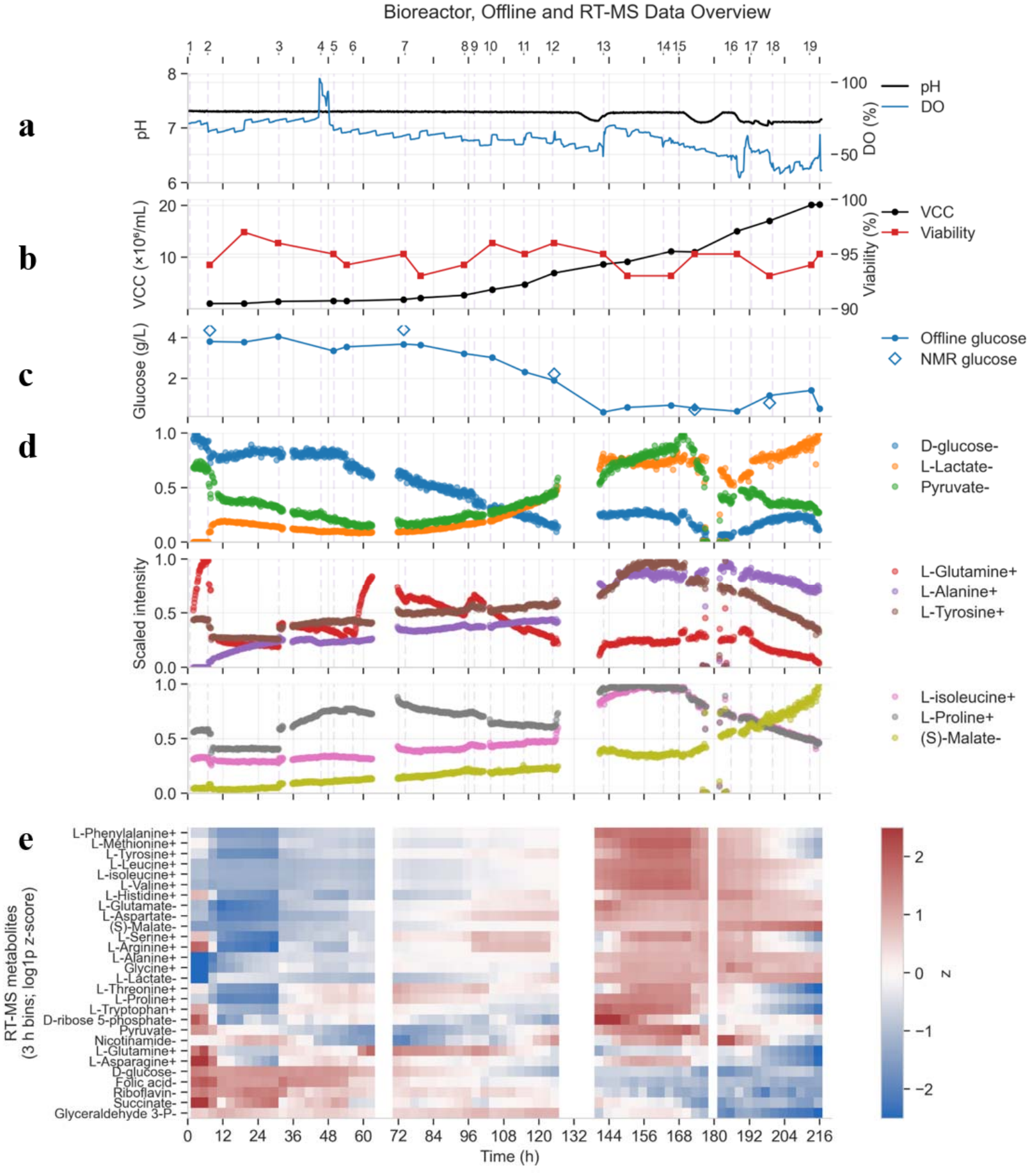
Overview of continuous culture reactor parameters and RTMet analysis of a CHO K1-HERC continuous culture. Top graph (**a**) depicts the continuous measurements of pH and dissolved oxygen (DO) during the run. Below this, viable cell counts and cell viability were measured twice daily throughout the continuous culture (**b**). Offline glucose measurements using a GlucCell device are shown in the blue line graph and are accompanied by ^1^H NMR measurements at selected time points (**c**), providing validation of the RTMet-based glucose measurements. Key metabolites associated with CHO bioprocess performance are shown in as scaled intensities (**d**), and a wider panel of relevant metabolites is presented as a heatmap in (**e**). The main events during the bioprocess are indicated above the plots and summarized in **Table S3**.

Continuous monitoring of extracellular metabolite levels, as enabled by RTMet, could prove particularly valuable to continuous cultures. However, the interpretation of these measurements is less straightforward in continuous cultures than that of batch cultures. In batch culture an increase in the extracellular concentration of a metabolite indicates production of that metabolite by the culture, except immediately after of bolus feed addition, whereas a decrease generally indicates net consumption. In a continuous culture by contrast, the measured concentration instead reflects the balance of cellular consumption or production, delivery in the feed and removal of the spent medium through the permeate. An increased concentration of a measured metabolite thus either means that the metabolite’s production exceeds its removal, or that that it is consumed slower than the continuous feed supplies, while a decrease may result from cellular uptake, dilution by the continuous addition of fresh medium, removal from the reactor, or a combination of these effects.

This makes the interpretation of the data of our proof-of-concept experiments less straightforward. Nevertheless, we think our approach is valuable as the monitoring of the continuous culture allowed us to see the impact of different feed regimes directly and to attempt to adapt our feed composition and concentration to the needs of the. In this first RTMet monitoring of a continuous culture we employed different feeds, primarily to test the capabilities of our system and to explore whether the levels of primarily glucose, glutamine, pyruvate amongst other nutrients could be managed. With further development, this approach could be applied in a more systematic and controlled manner to support the scale-up and industrial production of monoclonal antibodies ^38^.

However, the benefit of continuous culture is the potential to obtain a steady state of production if the media feed media meet the cellular requirements, and therefore different feeds were selected to observe metabolic responses *within the same culture* in response to real time data provided by RTMet. A detailed description of all bioreactor events is shown in (**Table S3**), but the feed regime selected was shown as **Table 1**.

**Table 1.** Selected feed regime during the RTMet.

| **Event** | **Time (h)** | **Description** |
|---|---|---|
| 1 | 0 | Start Condition: OptiCHO media *sans* glutamine and constant rate continuous feed (OptiCHO with 4 mM glutamine) |
| 2 | 6 | Bioreactor inoculation with 50 mL pre-culture. |
| 3 | 30 | Feed change to CD CHO with 4 mM glutamine |
| 5 | 49 | Feed change to 18g/L HIP CHO (added to CD CHO) |
| 6 | 56 | Feed change to 18g/L HIP CHO, 4mM glutamine |
| 7 | 73 | Feed change to 26g/L HIP CHO, 6mM glutamine |
| 8 | 94 | Feed change to 40g/L HIP CHO, 6mM glutamine |
| 13 | 141 | Feed change to 60g/L HIP CHO, 6mM glutamine |
| 15 | 167 | Feed change to 30g/L HIP CHO, 5g/L glucose, 10mM glutamine |
| 17 | 191 | Feed change to 24g/L HIP CHO, 10g/L glucose, 10mM glutamine |
| 19 | 212 | Continuous feed stopped |

The continuous culture reached 20.2 × 10⁶ cells/mL, approximately ten-fold higher than the maximum VCC measured in batch cultures. Glucose measurements obtained by RTMet, ^1^H NMR and the GlucCell analyser showed close agreement throughout the cultivation (**Fig. 5b** and **c**). Specifically, RTMet measurements correlated strongly with ^1^H NMR measurements with a Pearson corelation of *r* = 0.9983 (**Fig. S13**). Most other metabolites measured by both RTMet and ^1^H NMR also showed strong correlations between the two methods, validating the use of RTMet for monitoring key extracellular metabolites. In addition, the near-continuous RTMet measurements provided substantially higher temporal resolution than the discrete offline sampling methods, enabling observation of short-term metabolic responses to feed interventions that would not be captured by routine sampling alone. High resolution time course measurements of L-lactate, pyruvate, L-glutamate, L-alanine, L-tyrosine, L-isoleucine, L-proline and (S)-malate are shown in **Figure 5d** and below it, in **Figure 5e**, a hierarchically clustered heatmap of three-hour-binned data shows all consistently measured metabolites during the length of the process.

RTMet provided valuable high-resolution insights into the extracellular medium composition within the reactor during the full process from pre-inoculation until the end of the process. The RTMet monitoring of the reactor was started after the autoclaving water was replaced with OptiCHO media without glutamine and the start of the continuous feed pump providing OptiCHO with 4 mM glutamine at a constant rate. During this pre-inoculation phase pH was 7.31 and DO at 71 – 72%. The RT-MS data reflected the fresh-medium composition, with stable glucose signals of 0.7 × 10^6^, low lactate signals of 1 × 10^5^, and an increase in the glutamine signal from 2.2 × 10^8^ to 3.87 × 10^8^ as the supplemented feed entered the vessel. NMR analysis immediately before inoculation, at approximately 6 h, measured 1.6 mM lactate, 1.9 mM glutamine, 0.5 mM alanine, and 3.8 g/L glucose.

**6 h:** At 6 h the bioreactor was inoculated with 50 mL pre-culture to a starting VCC of 9.9 × 10^5^ mL^−1^ with 94% viability as measured from a sample immediately after inoculation. A rapid post-inoculation response was clear in the RTMet: lactate rose from 1.3 to 2.0 × 10^6^ by 12 h, alanine increased from 0.4 × 10^6^ to 3.8 × 10^6^, and glutamine fell from 3.87 × 10^8^ to 1.16 × 10^8^, and pyruvate and glucose also decreased, albeit this was less pronounced. The DO decreased somewhat before recovering again while the pH remained stable around 7.3. Where the lactate signal started to decline after the initial phase, alanine continued to rise until 24 h process time when it also stabilised. Around 19 h VCC was 1.02 × 10⁶ mL^−1^ with 97% viability and glucose was measured offline at 3.78 g/L.

**30 h:** VCC had increased to 1.40 × 10⁶ mL^−1^ with 96% viability and the feed was changed to CD CHO with 4 mM glutamine which could be observed as a clear change of the metabolite profile of the cultivation medium measured by RTMet as a result of this different medium entering the reactor gradually at the fixed continuous rate. **49 h:** the VCC had increased to 1.53 × 10⁶ mL^−1^ with 95% viability, and we added High Intensity Perfusion (HIP) Medium at an 18 g/L concentration to the feed bottle. Around **56 h** extra 4 mM glutamine was added to the feed medium as clearly observed in the RTMet results. The increase in glutamine indicated that its supply initially exceeded consumption, because of the relatively low cell density and a delayed metabolic response to the increased glutamine availability. The increased glutamine supply and the HIP medium feed had a clear impact on the cell culture. In the 56 h before this feed intervention, a continuous decline in pyruvate concentration was observed, indicating that this was consumed at a faster rate than it was supplied. This contrasted with certain other nutrients such as glucose that remained stable during this same period indicating that their consumption and supply were approximately balanced. The pyruvate decline was reversed, and its concentration began to increase, most likely in response to the extra available glutamine. The observed reversal in pyruvate concentration following glutamine supplementation may reflect altered utilisation of anaplerotic pathways linking glutamine and pyruvate metabolism ^39^. After the glutamine supply rate increased growth was accelerated (**Fig. 5a**), the DO started to decline, and glucose consumption started to outpace the supply rate as evidenced by a decrease of the glucose levels. This was accompanied by a similar decrease in glutamine, asparagine, proline and folate levels in the culture medium. A comparable rapid consumption of pyruvate was observed in our batch culture using CHO K1-HERC cells (**Fig. S12**) and this was similarly reversed to pyruvate production after a bolus addition of glutamine.

**70 h:** To prevent glutamine again reaching very low concentrations, as well as to prevent a further decline in proline and glucose concentrations, a more concentrated HIP medium with an additional 6 mM glutamine was added to the feed supply bottle. This had observable effects (event 7) but did not stem the decline in the levels of these nutrients. **97 h:** Therefore, an even more concentrated HIP medium was added to the feed medium bottle around 100 h of process time. At this point the culture level in the reactor had become low, so the feed pump was set to maximum feed rate to compensate, which again is clearly visible in the RTMet results. This higher concentrated medium seemed to be able to supply the cells with proline at the rate of consumption and the level of certain amino acids (e.g. histidine, tyrosine and phenylalanine) increased after this intervention. However, the now rapidly growing cells still consumed both glucose and glutamine faster than the continuous feed supplied, produced lactate and pyruvate at a high rate and the DO decreased. The later was compensated for by reducing the nitrogen supply to the gas mixture.

**141 h:** To prevent glucose and glutamine depletion, the concentration of the HIP feed was further increased. This feed medium stabilised glucose and glutamine levels, and the cells continued to grow. However, the RTMet results indicated a likely oversupply of other nutrients including methionine, valine and serine. This oversupply may have negatively affected cellular metabolism and increased the culture osmolarity, potentially contributing to the slight decrease in viability. **167 h:** Therefore, the next feed bottle replacement was considerably less concentrated on HIP CHO medium components and was supplemented with 5 g/L glucose and 10 mM glutamine (event 15). This caused a decrease in pyruvate levels and increased viability, while DO levels continued to decrease.

Following this, an imbalance between the feed rate and the culture medium removal rate caused the reactor to volume to fall below the minimum working volume and the RTMet loop to sample air for several hours. This was corrected for by extra addition of medium at event 16. The cells continued to grow well after this; however, glucose was still being consumed faster than being supplied by the constant continuous feed. **192 h:** Therefore, the feed medium for the last day was chosen to contain more glucose with 10 g/L glucose and 10 mM glutamine extra added to the HIP CHO medium. This stabilised glucose concentrations in the culture medium around 1 g/L, but glutamine was still being consumed faster than supplied to the rapidly growing cells and lactate and malate concentrations continued to increase.

At approximately **213 h**, the continuous feed was stopped, but the culture continued to be monitored. Following the ceasing of the feed supply, most consumed nutrients dropped rapidly. The most pronounced decreases were observed for pyruvate, glutamine, and glucose, with the latter decreasing from1.4 g/L to 0.5 g/L. Most amino acids also decreased, except for glutamate, glycine, and alanine, which increased during this final period together with lactate and malate. Cells continued to grow to a final concentration of 2.0 × 10^8^ mL^−1^ with a viability 95%.

Overall, despite repeated indications of glucose limitation, declining dissolved oxygen levels, and substantial lactate accumulation, the culture maintained high viability and reaching high cell density. This demonstrates the robustness of the CHO K1-HERC cell line under the investigated continuous conditions while also highlighting the value of RTMet monitoring for providing detailed insight into metabolic responses during continuous cultivation, which can guide feed supply strategies.

A set of consistently measured metabolites are depicted in a clustered heatmap which reveals temporal patterns in extracellular metabolite abundance throughout the continuous culture (**Fig. 5d**). Hierarchical clustering analysis of this RTMet data reveals four main groups of metabolites (**Fig. S14**). One group consists of those metabolites that started high and were lower later in the run. This group consists mainly of vitamins and glucose and shows correlation with pH and DO. This might indicate the different feed media supplied these nutrients at a lower rate than their consumption ^40,41^. Glutamine is found in the second group, which comprises those metabolites that were initially lower in abundance and increased when the highly concentrated feed was applied. This addition of glutamine led to a third group, which included nicotinamide, pyruvate and R-2,3,dihydroxy-3-metylpentanoate. Initially, these metabolites were at relatively high level and then decreased as the main consumption for cells, then increased upon addition of the highly concentrated medium. The last group of metabolites was considered as the cellular production (*e.g*. L-phenylalanine), which showed low level at the beginning with low cell density, while the increasing of cell density, these metabolites were produced ^42^. These metabolomic data revealed that the altered metabolic phenotype of CHO K1-HERC highlighted several potential metabolic engineering targets, such as glutaminase involved in glutamine metabolism ^43^, lactate dehydrogenase A involved in lactate production ^44^, and pyruvate dehydrogenase regulating mitochondrial carbon flux ^45^. Engineering these pathways could potentially improve nutrient utilisation and enhance energy efficiency ^43,44^, ultimately supporting higher recombinant protein productivity and more robust bioprocess performance.

Further Pearson analysis showed that many metabolites detected offline using NMR correlate well with RTMet measures (∣*r*∣ > 0.75) (**Fig. S1b** – **h** and **Fig. S13**), including key process parameters such as L-aspartate, L-isoleucine and L-lactate. This analysis indicated that RTMet can be used for the monitoring of CHO cell bioprocess, providing an unprecedented temporal resolution and deep insights into cellular dynamics.

## 4 Conclusion

In this study, we used a new landing-pad based genomic integration system as a cellular engineering tool to create a stabile trastuzumab producing cell line, CHO K1-HERC. The robust, stable trastuzumab (Herceptin) expression of this cell line makes it a good model system for mAb production cell lines used in the pharmaceutical industry. Comparison of the trastuzumab-producing cell line with the parental CHO K1 suspension cell line revealed clear differences in their metabolism. The extended RTMet approach we used in this study enabled observation of cellular metabolism in much greater detail than previous on-line, model-free method, both in terms of temporal resolution and the number of metabolites. The observed alterations in the metabolic phenotype of CHO K1-HERC highlighted several potential metabolic engineering targets, such as glutaminase and pyruvate dehydrogenase. Together these results demonstrate that RTMet can provide high-resolution and time-resolved analysis of engineered CHO cell bioprocess systems and improve our understanding of the dynamic metabolic requirements of different mAb producing CHO cell lines.

## Acknowledgement

We would like to thank EPSRC-SFI grant (EP/V042882/1) for the supporting of this project. We would thank Juraj Bella for his assistance in establishing the ^1^H NMR metabolomics protocol for us and the University of Edinburgh School of Chemistry NMR facility for maintaining and running the NMR facility. We would like to thank Fraser Massie and Andrew MacKenzie at the EdinOmics research facility (RRID: SCR_021838) (the University of Edinburgh, UK) for carrying out the Seahorse assays.

## Author Contributions

All authors have read, reviewed, edited and approved the final version of the manuscript. And all authors have made substantial contributions:

Yuandi Zhao: Writing (Original Draft), Investigation, Formal Analysis, Data Curation and Visualisation.

Bart Pander: Methodology, Investigation, Validation, Formal Analysis, Data Curation and Visualisation.

Luke Johnston: Methodology, Investigation and Writing (Major Review & Editing).

Dirk-Jan Kleinjan: Methodology, Investigation, Resources and Visualisation.

Caroline Wardrope: Methodology, Investigation and Resources

Jessica Maree O’Loughlin: Programming Code and Analysis.

Susan J. Rosser: Resources, Supervision, Project Administration and Funding Acquisition

Karl Burgess: Conceptualisation, Methodology, Resources, Writing (Major Review & Editing), Supervision, Project Administration and Funding Acquisition

