## Supplemental Files for "Time-Resolved Monitoring of mAb-Producing Chinese Hamster Ovary Cells Metabolism Using Real-Time Metabolomics"

**Table S1**. The metabolites identified by NMR based targeted profiling.

| **Metabolite** | ***δ* 1H (ppm)** |
| --- | --- |
| Acetate | 1.9 |
| Alanine | 3.8, 1.5 |
| Arginine | 7.2, 6.7, 3.8, 3.2, 1.9, 1.9, 1.7, 1.6 |
| Asparagine | 7.6, 6.9, 4.0, 2.9, 2.8 |
| Aspartate | 3.9, 2.8, 2.7 |
| Choline | 4.1, 3.5, 3.2 |
| Ethanol | 3.7, 1.2 |
| Formate | 8.4 |
| Glucose | 5.2, 4.6, 3.9, 3.8, 3.8, 3.8, 3.7, 3.7, 3.5, 3.5, 3.5, 3.4, 3.4, 3.2 |
| Glutamate | 3.7, 2.4, 2.3, 2.1, 2.0 |
| Glutamine | 7.6, 6.9, 3.8, 2.5, 2.4, 2.1, 2.1 |
| Glycine | 3.5 |
| Histidine | 7.9, 7.1, 4.0, 3.2, 3.1 |
| Isoleucine | 3.7, 2.0, 1.5, 1.2, 1.0, 0.9 |
| Lactate | 4.1, 1.3 |
| Leucine | 3.7, 1.7, 1.7, 1.7, 1.0, 0.9 |
| Lysine | 3.7, 3.0, 1.9, 1.9, 1.7, 1.5, 1.4 |
| Methionine | 3.8, 2.6, 2.2, 2.1, 2.1 |
| Niacinamide | 8.9, 8.7, 8.2, 8.2, 7.6, 7.4 |
| Phenylalanine | 7.4, 7.4, 7.3, 4.0, 3.3, 3.1 |
| Proline | 4.1, 3.4, 3.3, 2.3, 2.1, 2.0, 2.0 |
| Pyruvate | 2.4 |
| Riboflavin | 8.0, 8.0, 5.1, 5.0, 4.4, 4.0, 3.9, 3.9, 3.7, 2.6, 2.5 |
| Serine | 4.0, 3.9, 3.8 |
| Succinate | 2.4 |
| Threonine | 4.2, 3.6, 1.3 |
| Tryptophan | 10.2, 7.7, 7.5, 7.3, 7.3, 7.2, 4.0, 3.5, 3.3 |
| Tyrosine | 7.2, 6.9, 3.9, 3.2, 3.0 |
| Valine | 3.6, 2.3, 1.0, 1.0 |
| trans-4-Hydroxy-L-proline | 4.7, 4.3, 3.5, 3.3, 2.4, 2.1 |

**Table S2**. Overview of the mean specific growth rates at each day using CD CHO medium. µ(N) is specific growth rate in cell number and µ(V) is specific growth rate in terms of cell volume.

| **Day** | **Viable Cell Count** | **CHO K1** | | |  | **CHO K1-HERC** | | |
| --- | --- | --- | --- | --- | --- | --- | --- | --- |
|  |  | **Rep1** | **Rep2** | **Rep3** |  | **Rep1** | **Rep2** | **Rep3** |
| 0 | (10^6^ mL^-1^) | 0.7 | 1.2 | 1.8 |  | 0.4 | 1.4 | 1.1 |
|  | µ (N) | 1.3 | 2.1 | 1.6 |  | 1.4 | 1.0 | 1.9 |
|  | µ (V) | 1.5 | 2.4 | 1.6 |  | 1.6 | 1.2 | 2.3 |
| 1 | (10^6^ mL^-1^) | 1.7 | 3.7 | 4.7 |  | 1.1 | 2.8 | 3.3 |
|  | µ (N) | 1.7 | 1.0 | 1.0 |  | 0.6 | 0.4 | 0.3 |
|  | µ (V) | 1.6 | 0.9 | 0.9 |  | 0.6 | 0.3 | 0.2 |
| 2 | (10^6^ mL^-1^) | 4.8 | 7.6 | 9.3 |  | 1.8 | 3.9 | 4.2 |
|  | µ (N) | 0.7 | 0.4 | 0.1 |  | 0.7 | 0.0 | 0.1 |
|  | µ (V) | 0.6 | 0.3 | 0.0 |  | 0.6 | 0.1 | 0.0 |
| 3 | (10^6^ mL^-1^) | 8.2 | 1.1 | 1.0 |  | 3.0 | 3.8 | 4.6 |
|  | µ (N) | ND | ND | ND |  | ND | ND | ND |
|  | µ (V) | ND | ND | ND |  | ND | ND | ND |

ND = not determined.

**Table S3**. Experiment events.

| **Label** | **Time (h)** | **Event** |
| --- | --- | --- |
| 1 | 0.00 | Pump out water and pump in OptiCHO medium; Start Feed: OptiCHO + 4 mM Gln |
| 2 | 6.18 | Inoculation |
| 3 | 30.50 | Switch Feed: CD CHO + 4 mM Gln |
| 4 | 44.82 | Feed pump: Set to max (3 h) |
| 5 | 49.28 | Minor foam event; Addition to feed bottle: 500 ml HIP CHO Medium (18 g/L) to 200 ml CD CHO residual |
| 6 | 55.75 | Add Gln to feed bottle: Final concentration 4 mM |
| 7 | 73.65 | Add Feed to feed bottle: 100 ml HIP CHO Medium + Gln (Final: 26 g/L HIP CHO and 6 mM Gln) |
| 8 | 94.00 | Feed pump: Purge to top up culture level |
| 9 | 97.33 | Addition to feed bottle: 500 ml 40 g/L HIP CHO Medium + 6 mM Glutamine |
| 10 | 102.75 | Gas adjustment: Lowered N_2_ to 30 mL/min to increase relative O_2_ |
| 11 | 114.25 | Gas adjustment: Lowered N_2_ to 20 mL/min to increase relative O_2_ |
| 12 | 124.00 | Gas adjustment: Lowered N_2_ to 10 mL/min and air to 250 mL/min |
| 13 | 141.50 | Switch Feed: 60 g/L HIP CHO Medium + 6 mM Gln; Gas adjustment: Increased air to 270 mL/min |
| 14 | 162.00 | Feed pump: Purge to top up culture level |
| 15 | 167.25 | Add Feed to feed bottle: 500 ml HIP CHO Medium (30 g/L) + 5 g/L Glc + 10 mM Gln |
| 16 | 185.00 | Reactor drained too low over night RTMet was sampling headspace.  Feed pump to max to top up culture level |
| 17 | 191.92 | O_2_ supply started.  Addition to feed bottle: 600 ml HIP CHO Medium (24 g/L) + 10 g/L Glc + 10 mM Gln |
| 18 | 199.25 | Increased O_2_ to 10 mL/min/pulse |
| 19 | 212.00 | Stopped feed supply |

**(a)** CD CHO medium

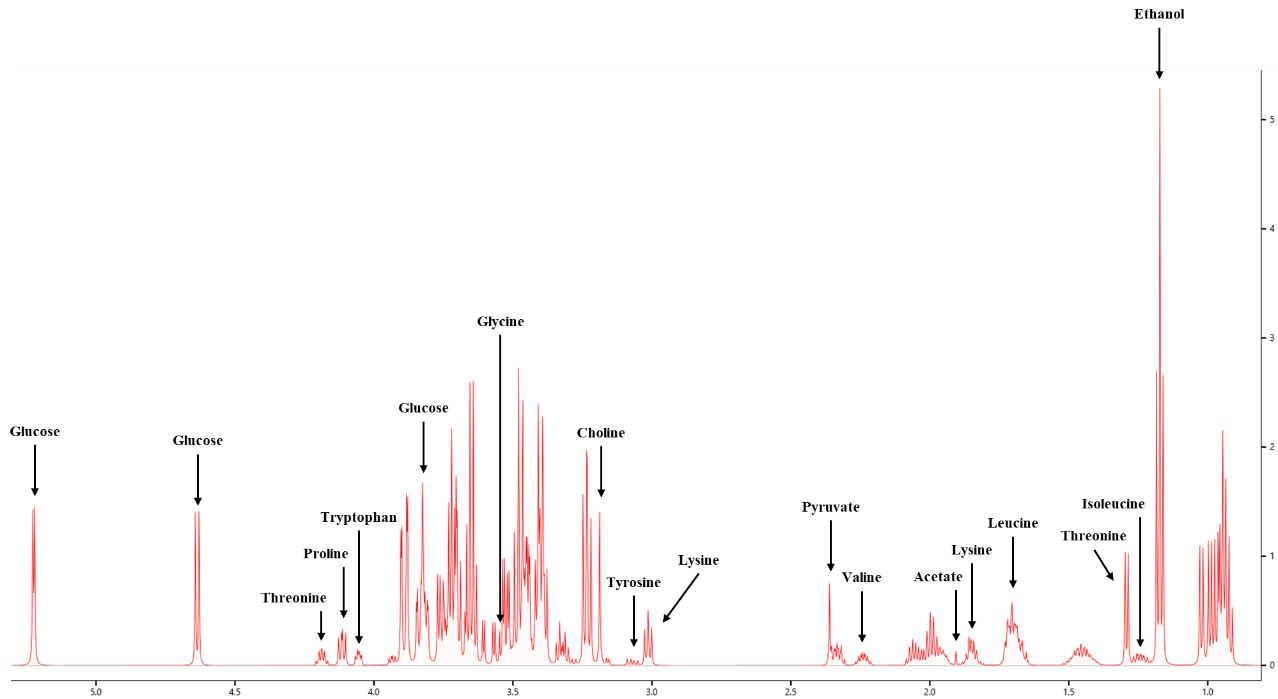

**(b)** Feed medium

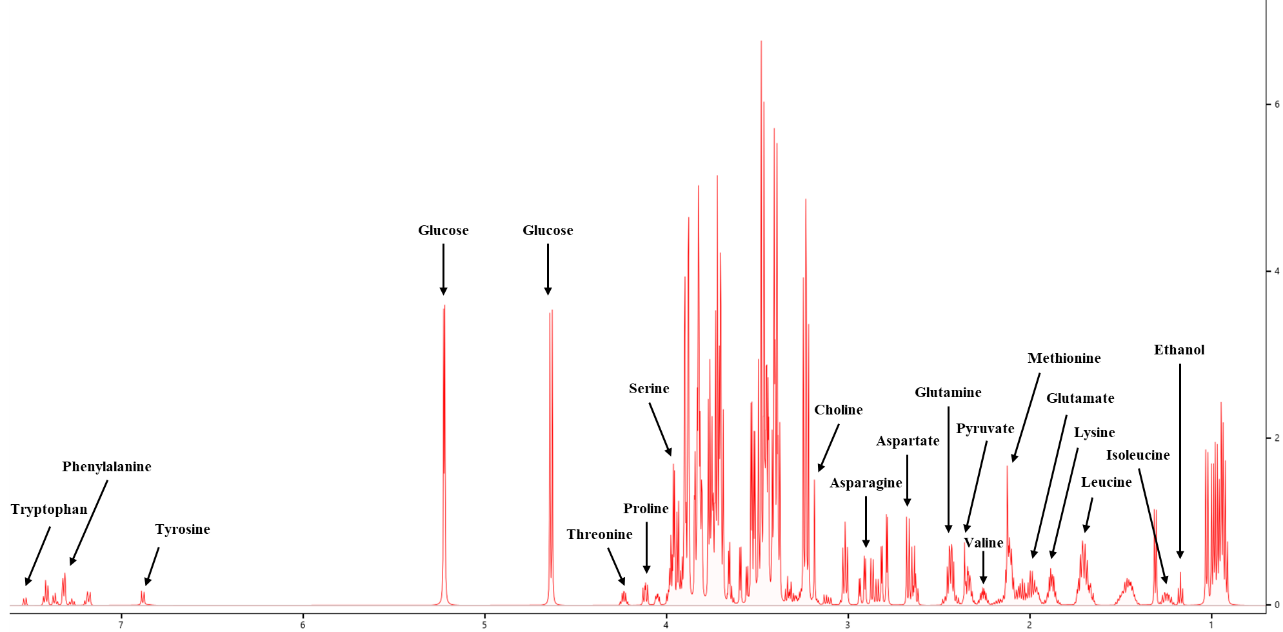

(**c**) RTMet of CHO K1-HERC cells (Day 1)

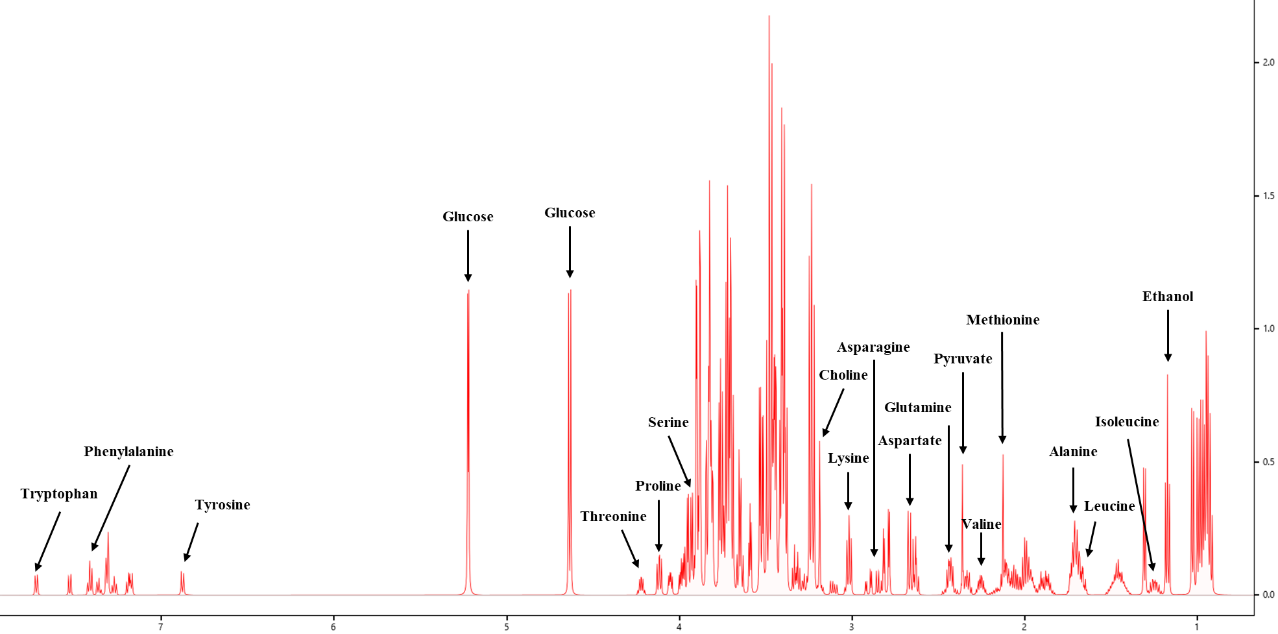

(**d**) RTMet of CHO K1-HERC cells (Day 1)

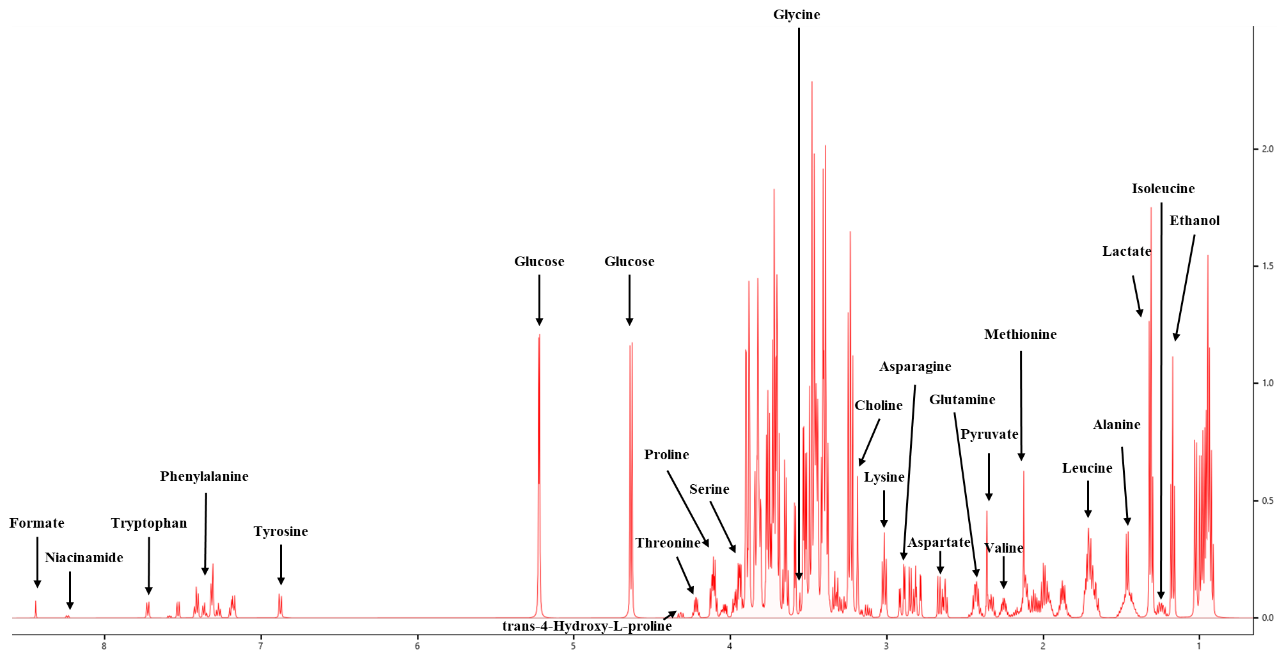

(**e**) RTMet of CHO K1-HERC cells (Day 3)

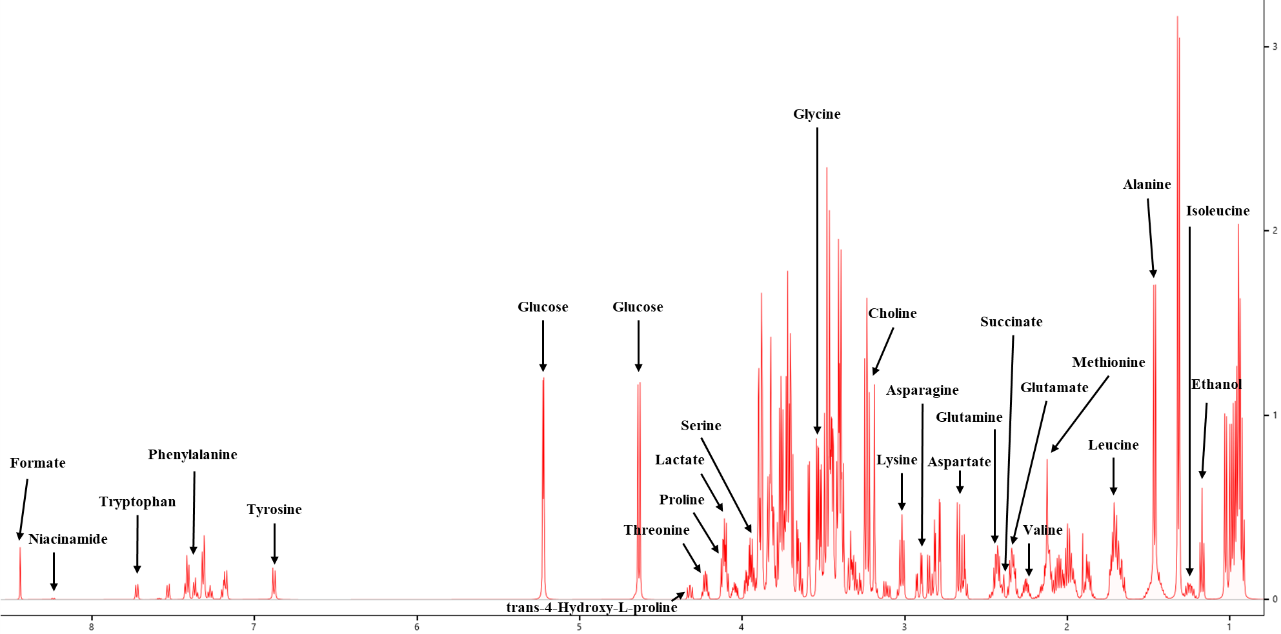

(**f**) RTMet of CHO K1-HERC cells (Day 5)

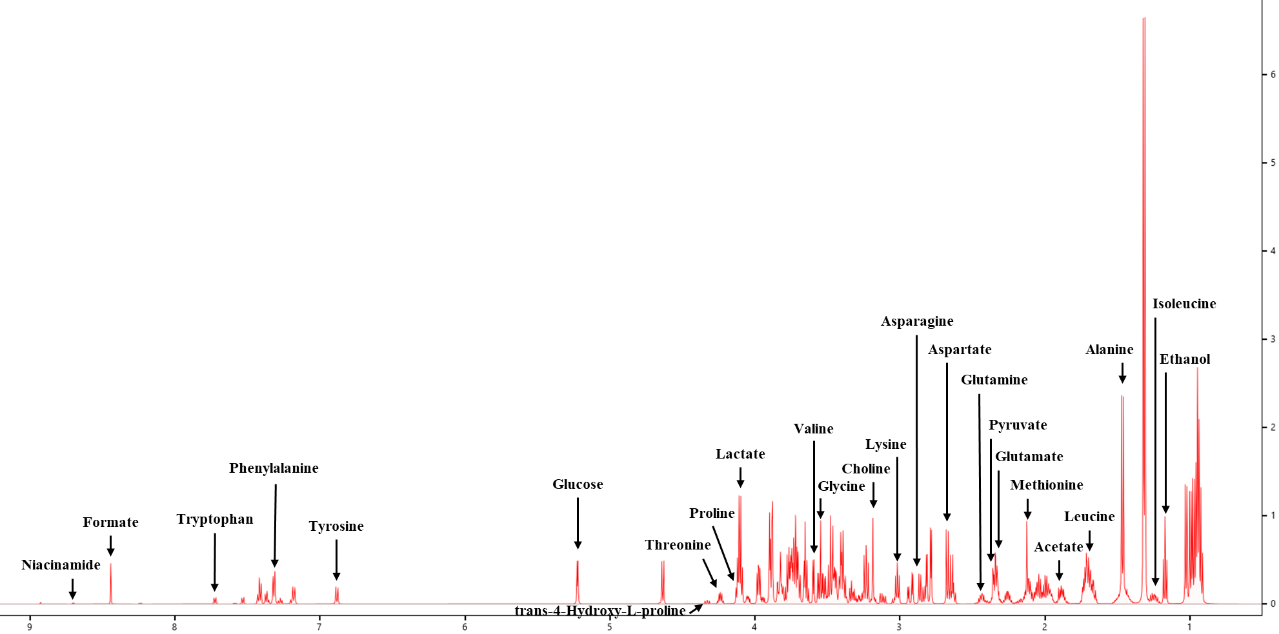

(**g**) RTMet of CHO K1-HERC cells (Day 7)

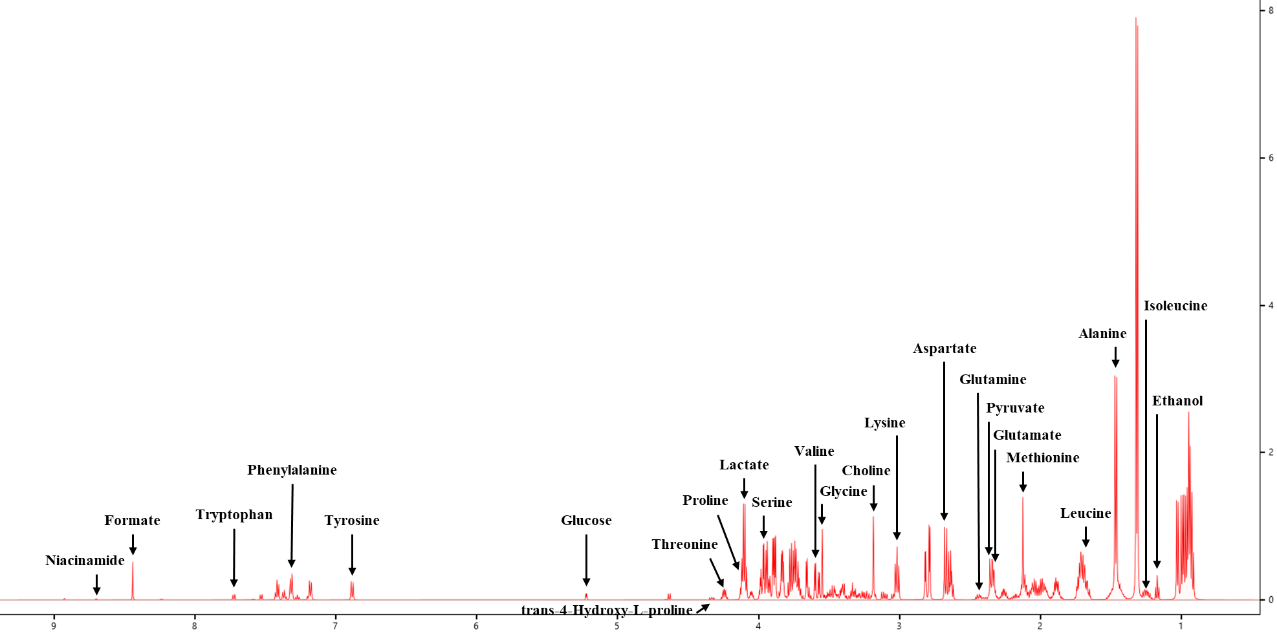

(**h**) RTMet of CHO K1-HERC cells (Day 8)

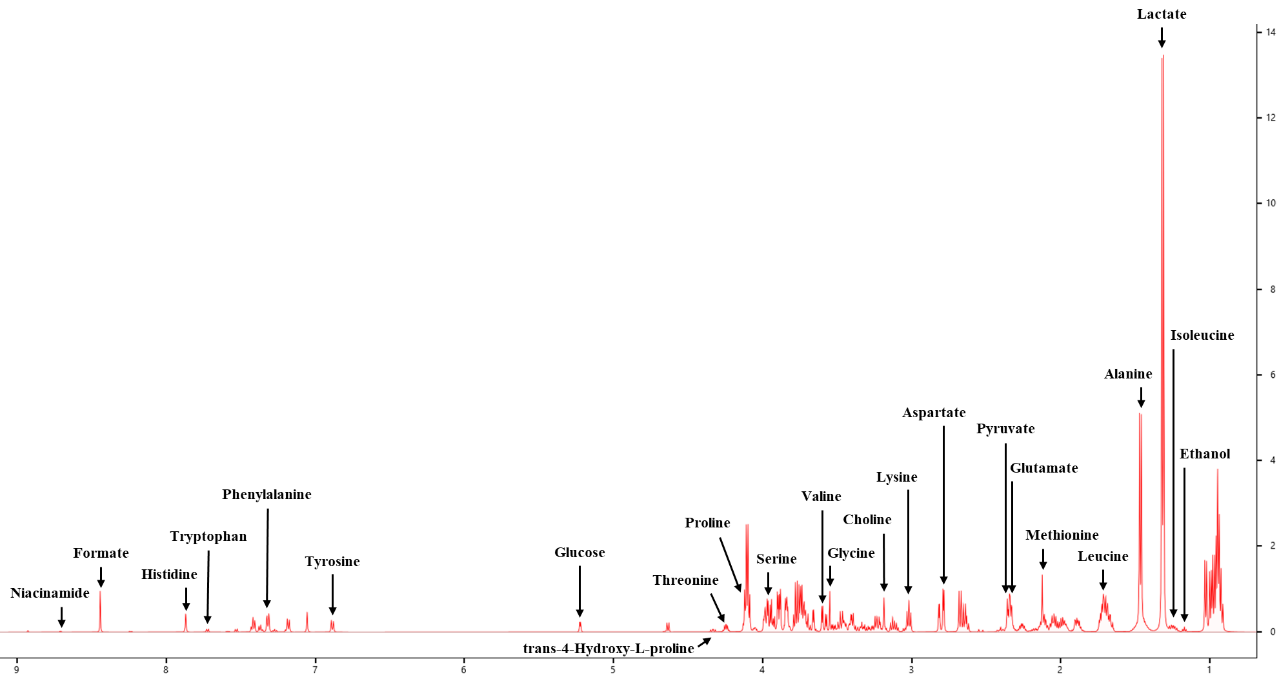

(**i**) TubeSpin bioreactor cultivation 1 of CHO K1 cells – rep 1

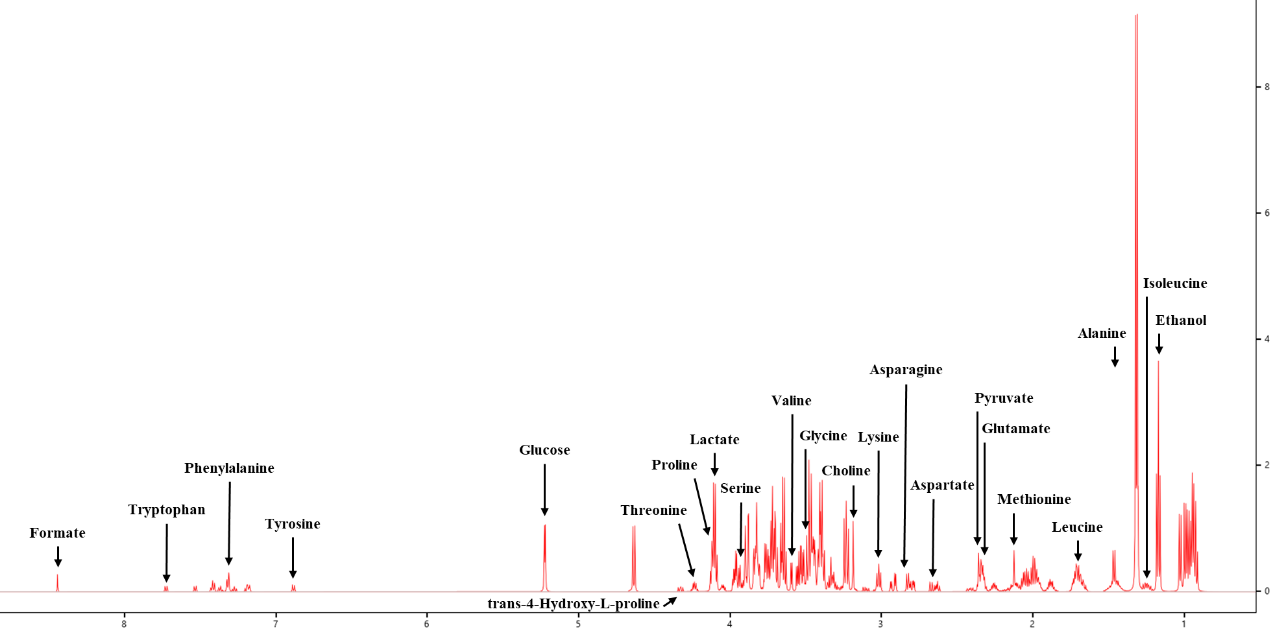

(**j**) TubeSpin bioreactor cultivation 1 of CHO K1 cells – rep 2

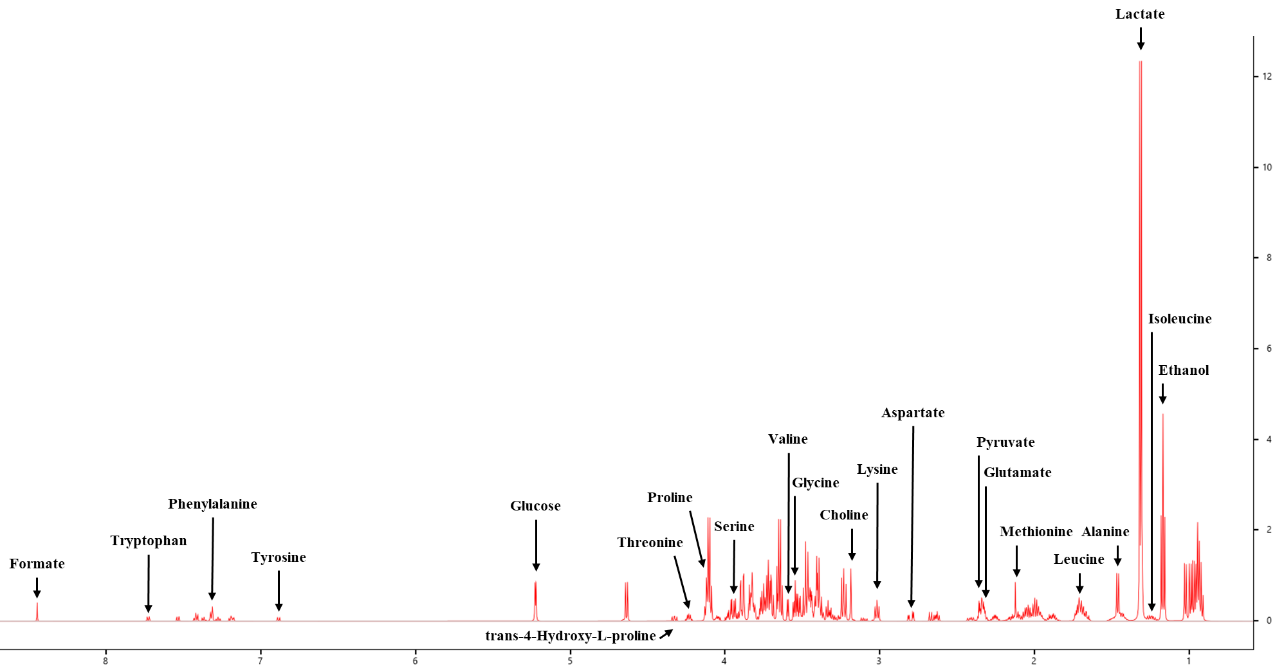

(**k**) TubeSpin bioreactor cultivation 1 of CHO K1 cells – rep 3

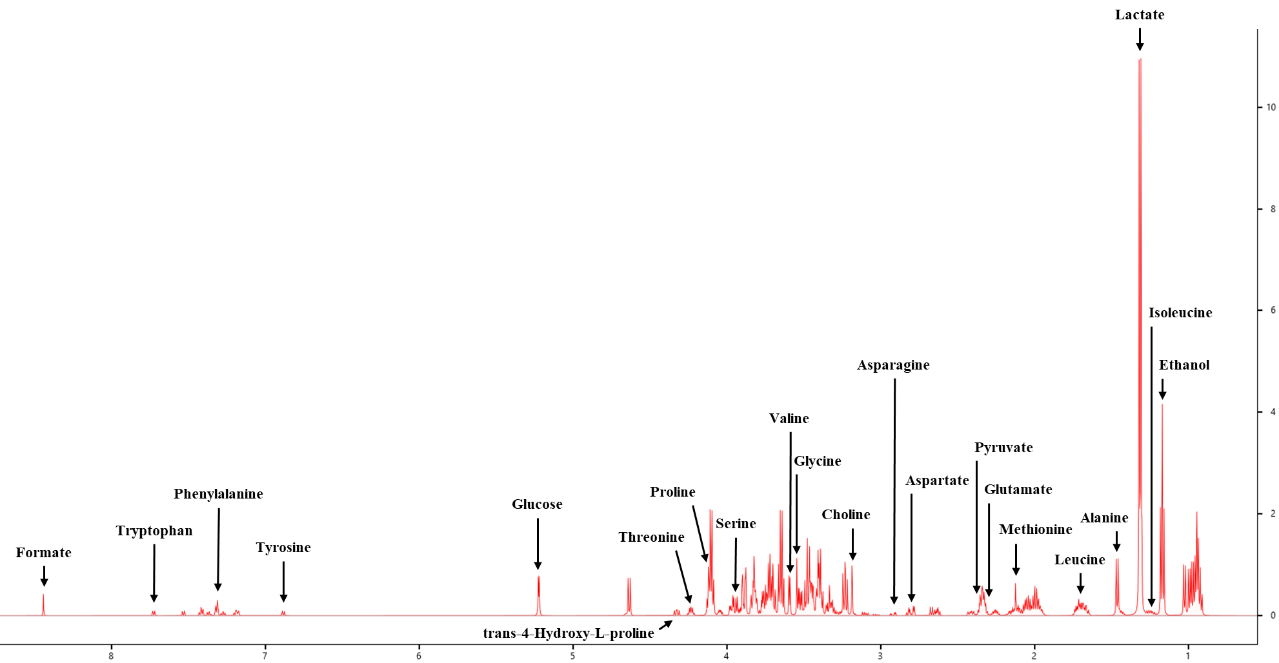

(**l**) TubeSpin bioreactor cultivation 2 of CHO K1 cells – rep 1

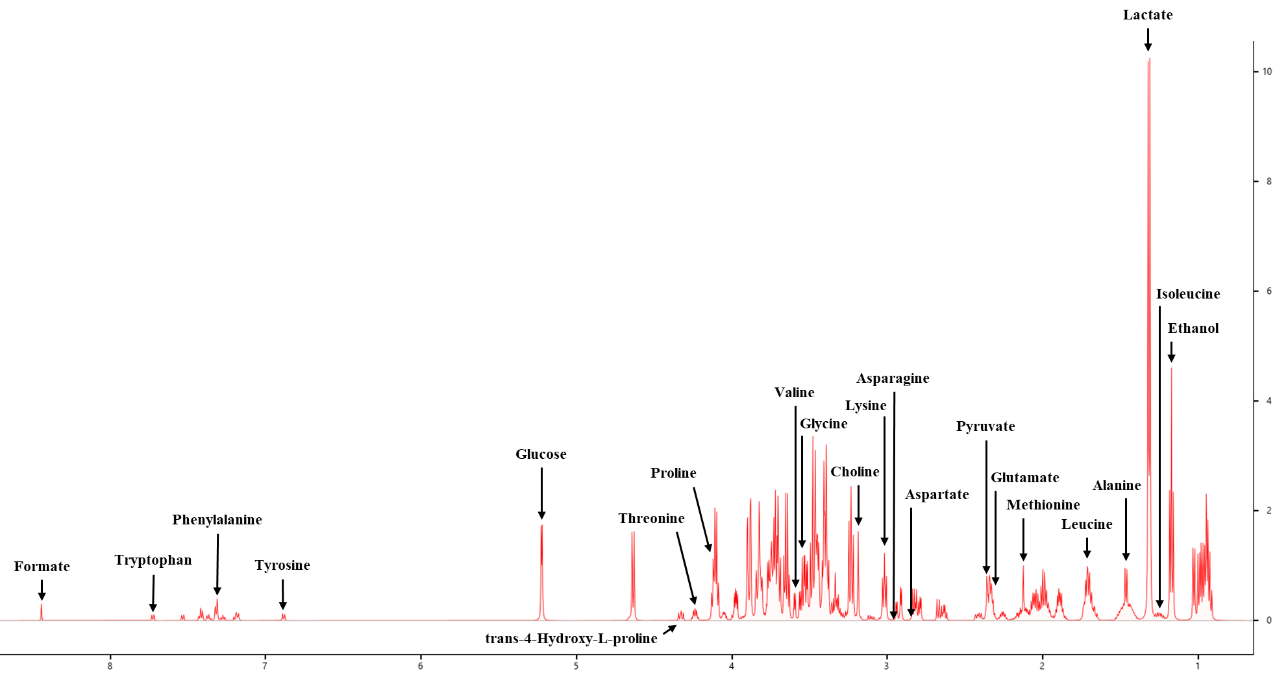

(**m**) TubeSpin bioreactor cultivation 2 of CHO K1 cells – rep 2

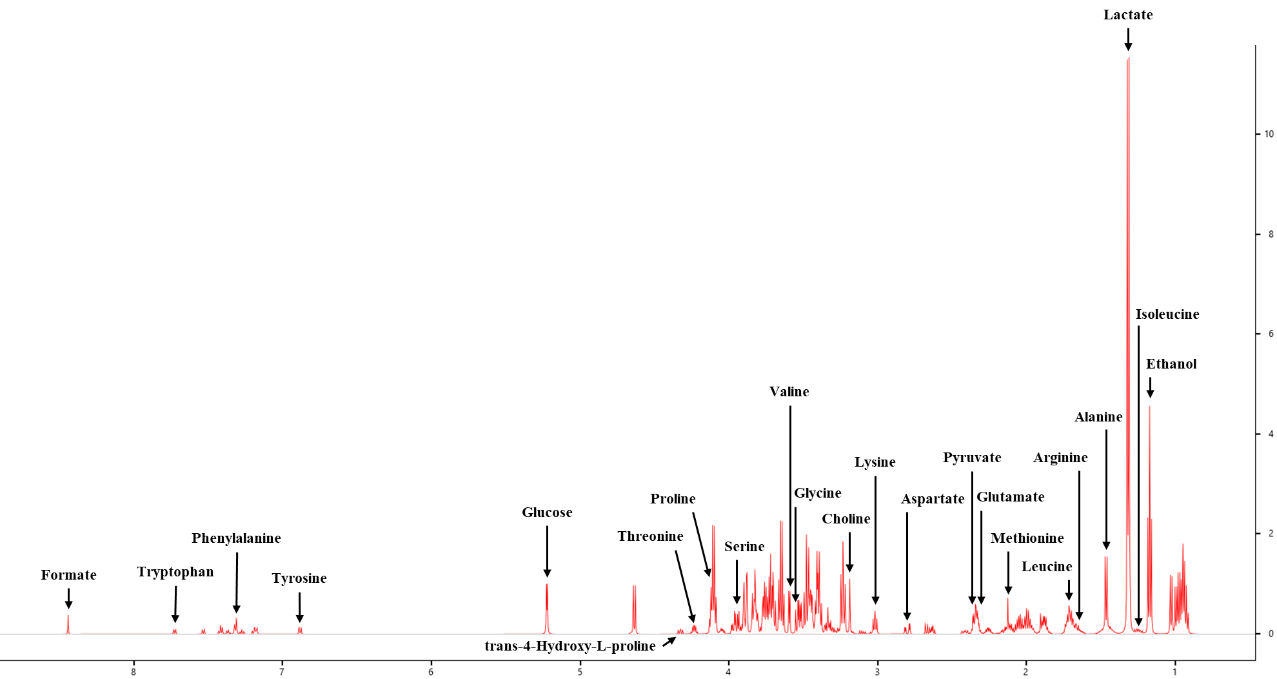

(**n**) TubeSpin bioreactor cultivation 2 of CHO K1 cells – rep 3

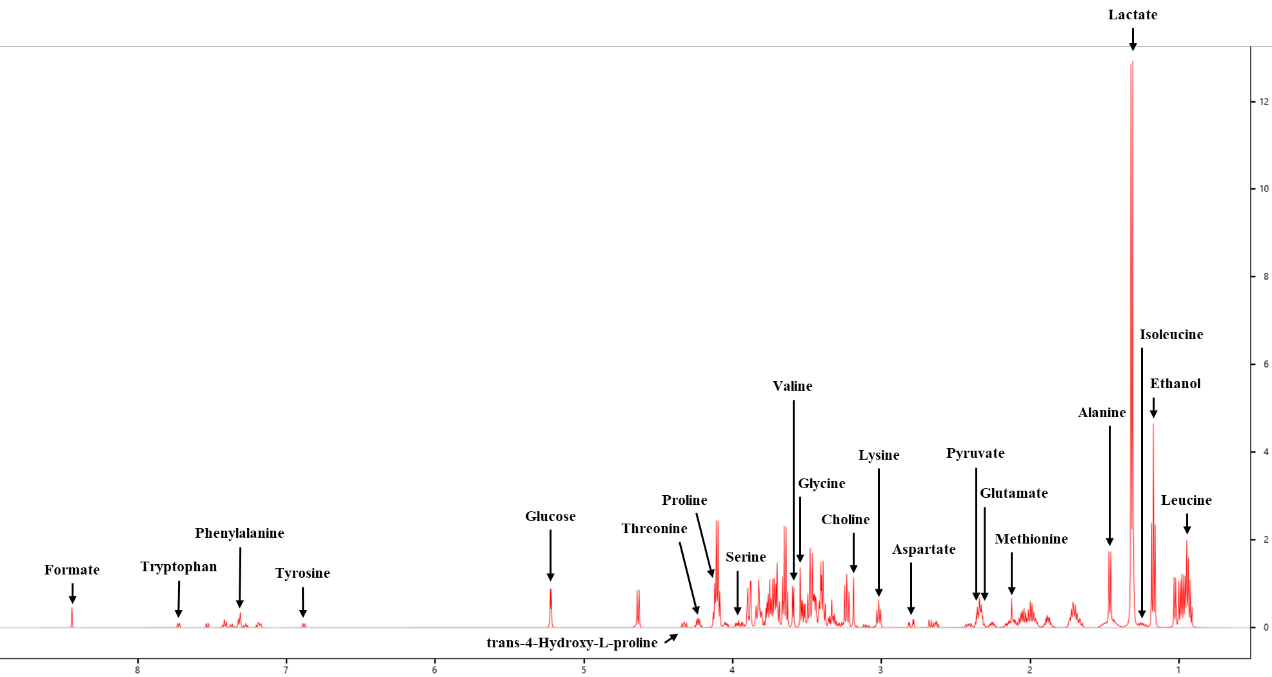

(**o**) TubeSpin bioreactor cultivation 3 of CHO K1 cells – rep 1

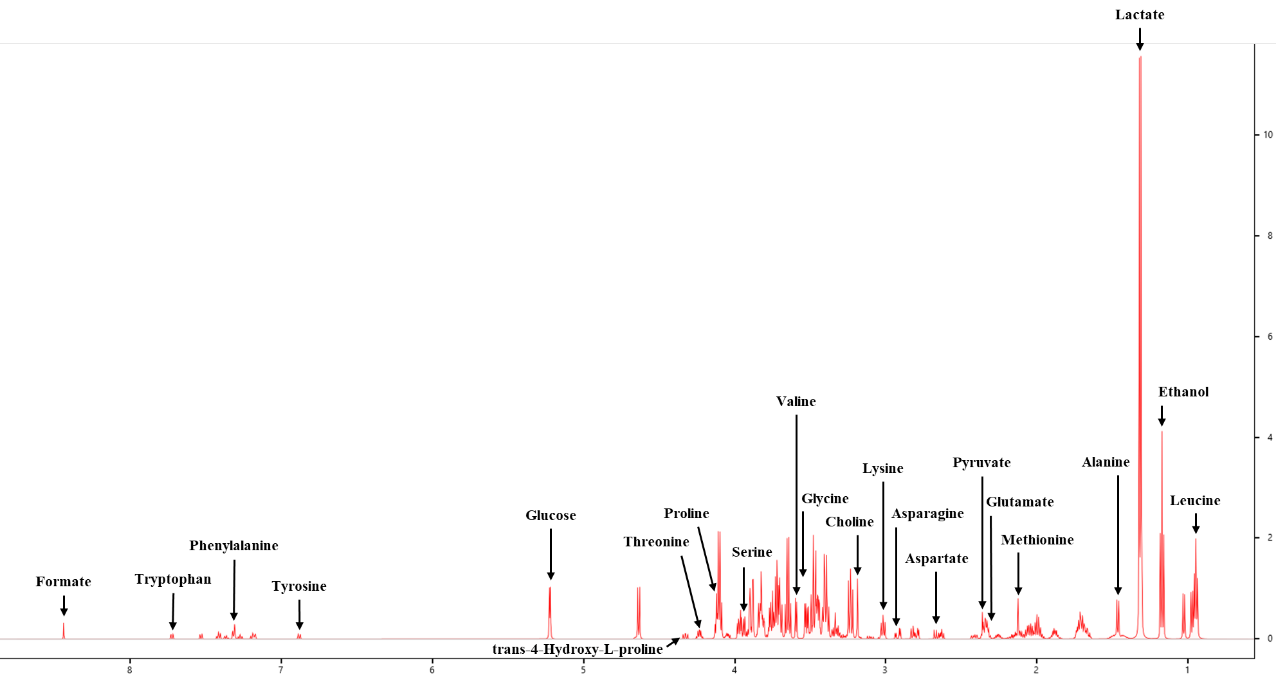

(**p**) TubeSpin bioreactor cultivation 3 of CHO K1 cells – rep 2

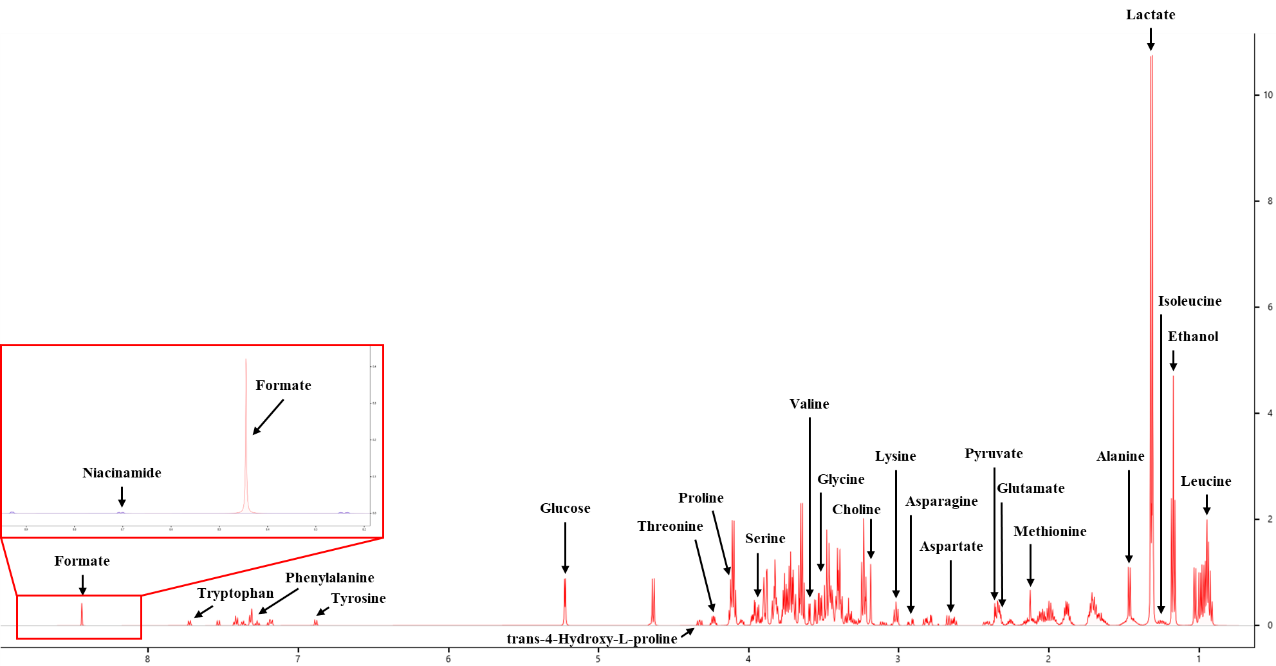

(**q**) TubeSpin bioreactor cultivation 3 of CHO K1 cells – rep 3

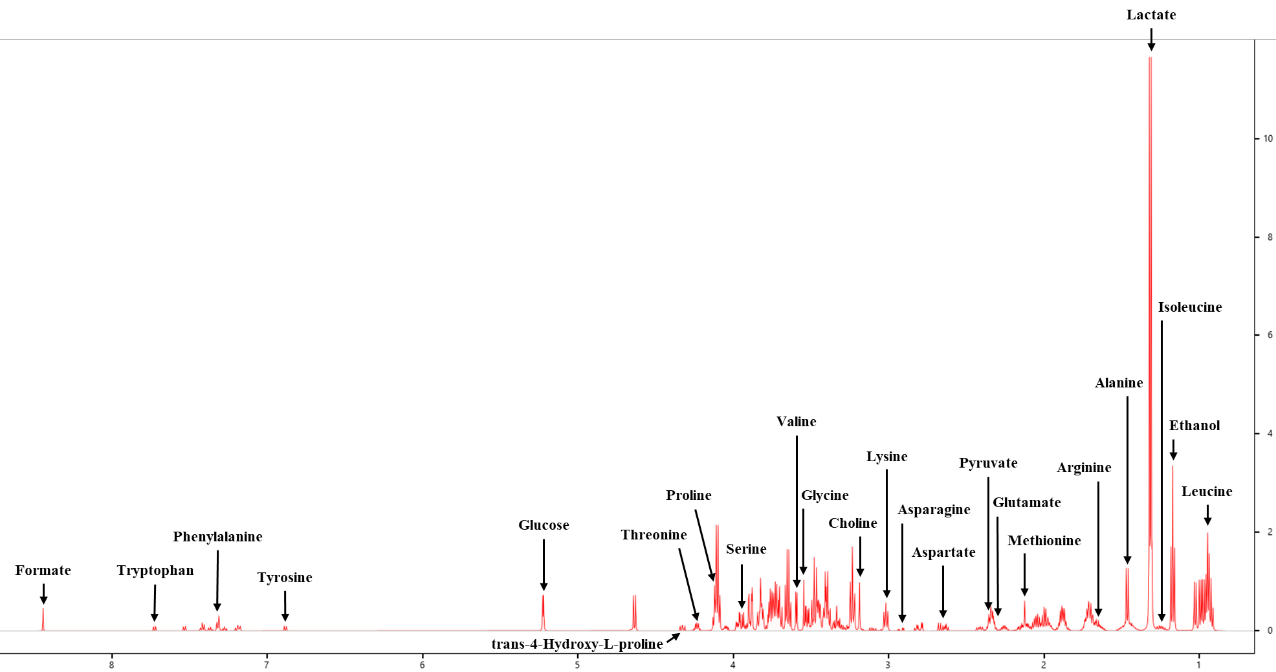

(**r**) TubeSpin bioreactor cultivation 1 of CHO K1-HERC cells – rep 1

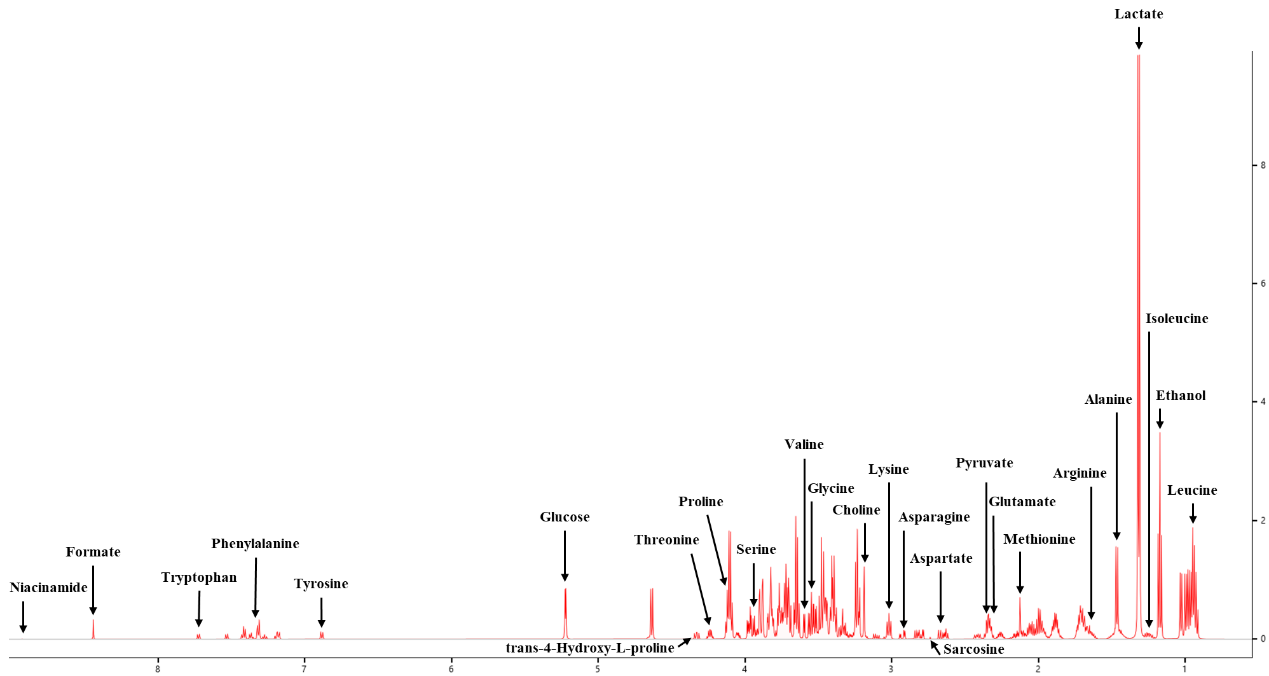

(**s**) TubeSpin bioreactor cultivation 1 of CHO K1-HERC cells – rep 2

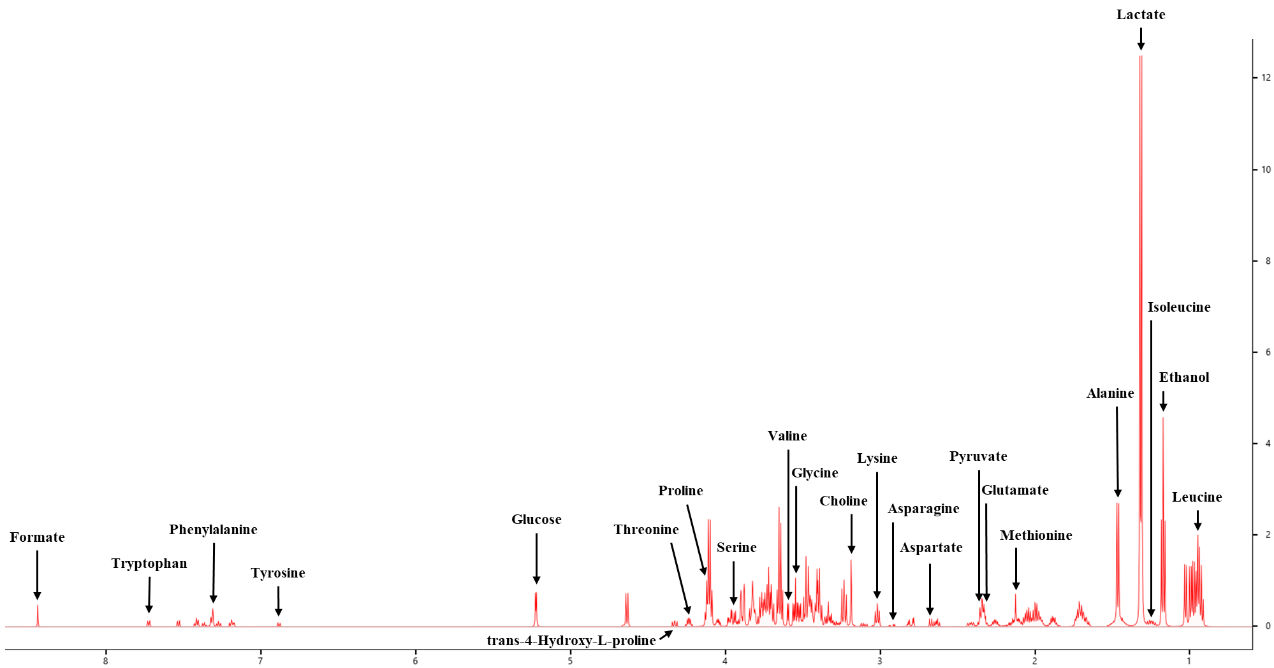

(**t**) TubeSpin bioreactor cultivation 1 of CHO K1-HERC cells – rep 3

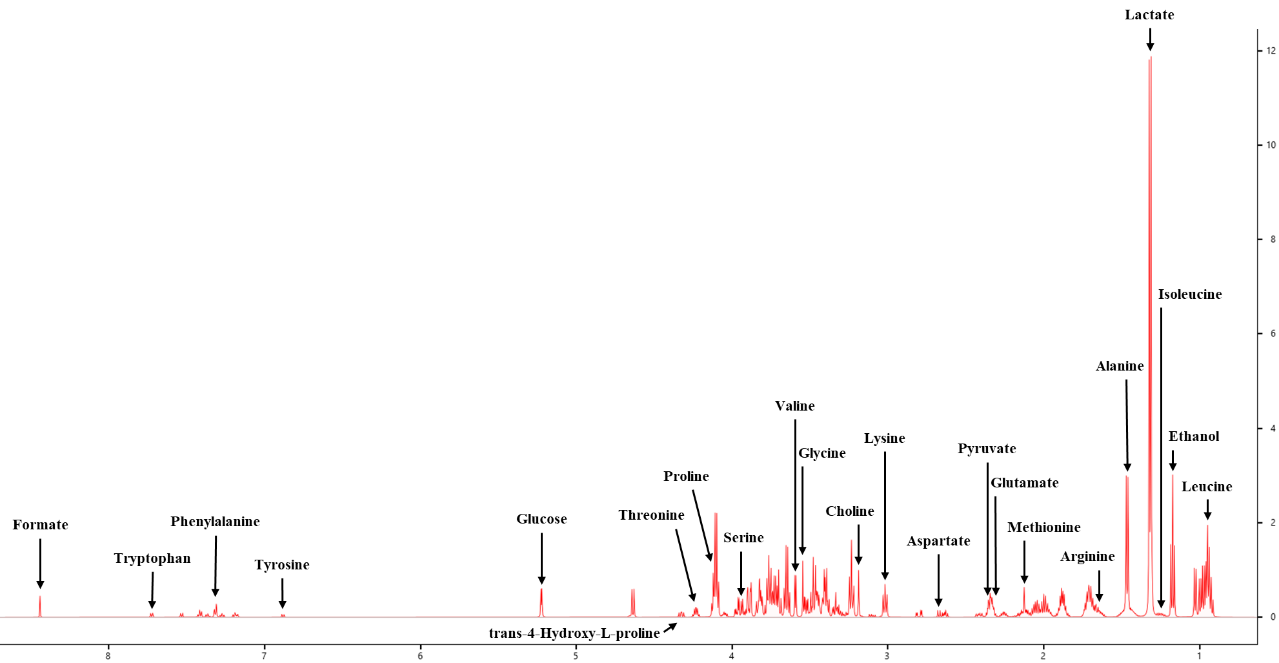

(**u**) TubeSpin bioreactor cultivation 2 of CHO K1-HERC cells – rep 1

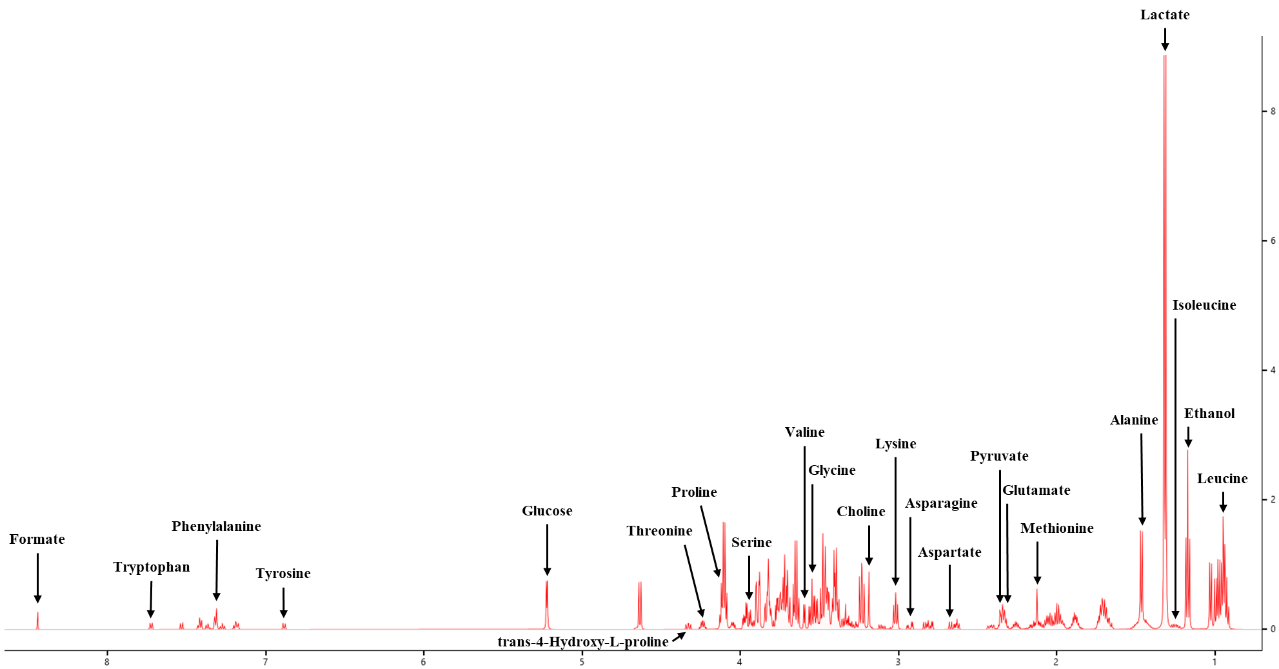

(**v**) TubeSpin bioreactor cultivation 2 of CHO K1-HERC cells – rep 2

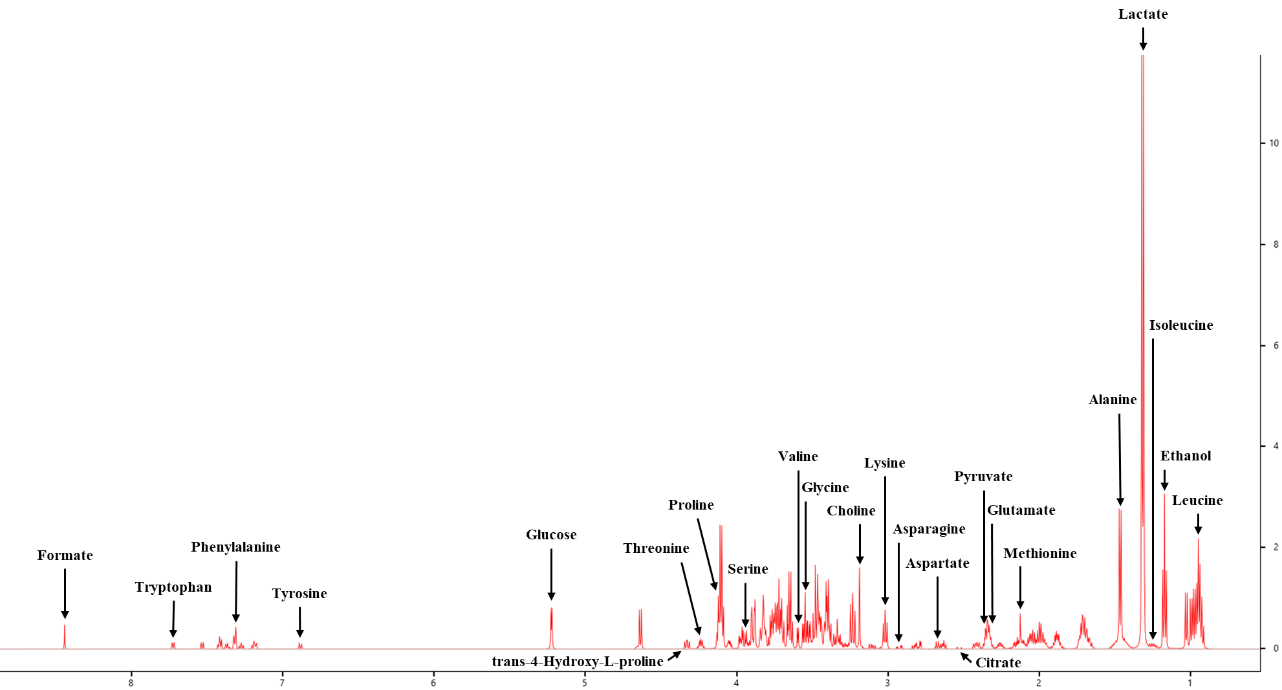

(**w**) TubeSpin bioreactor cultivation 2 of CHO K1-HERC cells – rep 3

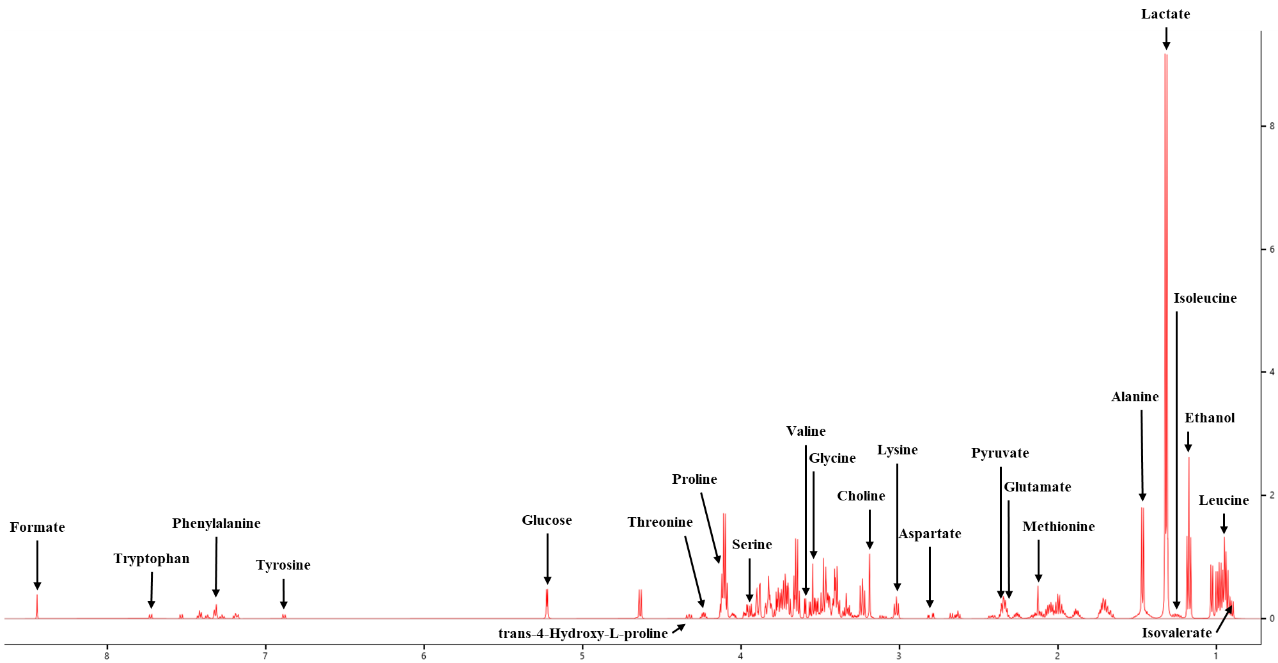

(**x**) TubeSpin bioreactor cultivation 3 of CHO K1-HERC cells – rep 1

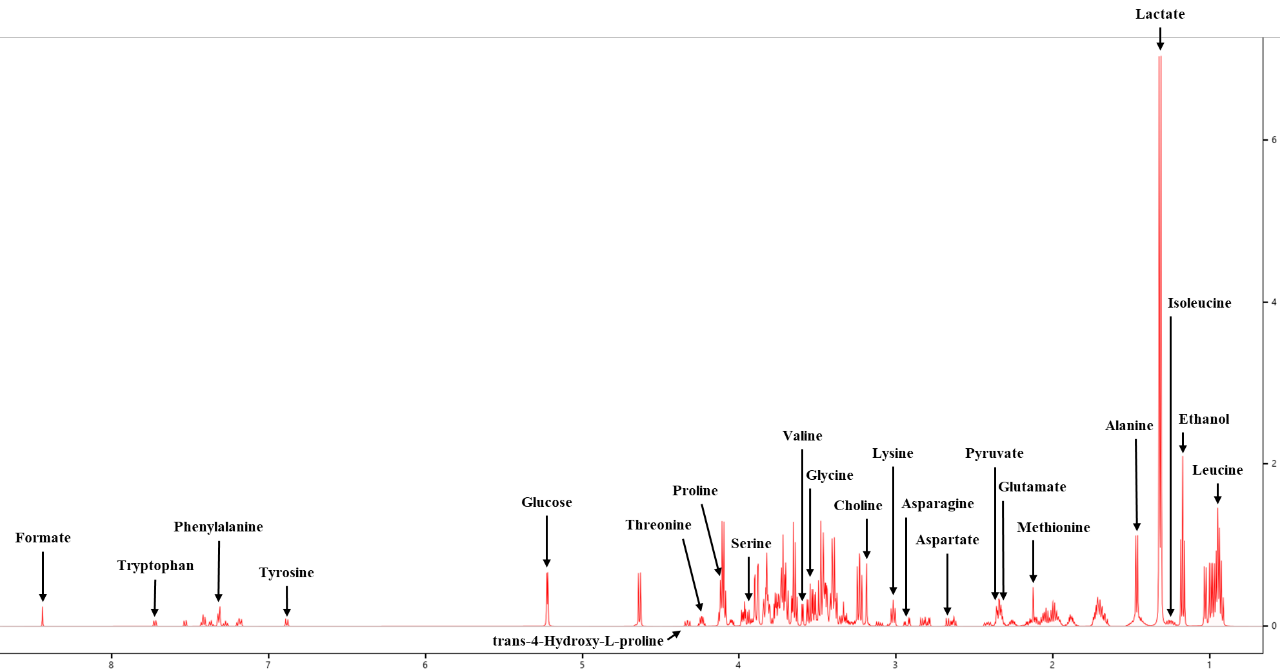

(**y**) TubeSpin bioreactor cultivation 3 of CHO K1-HERC cells – rep 2

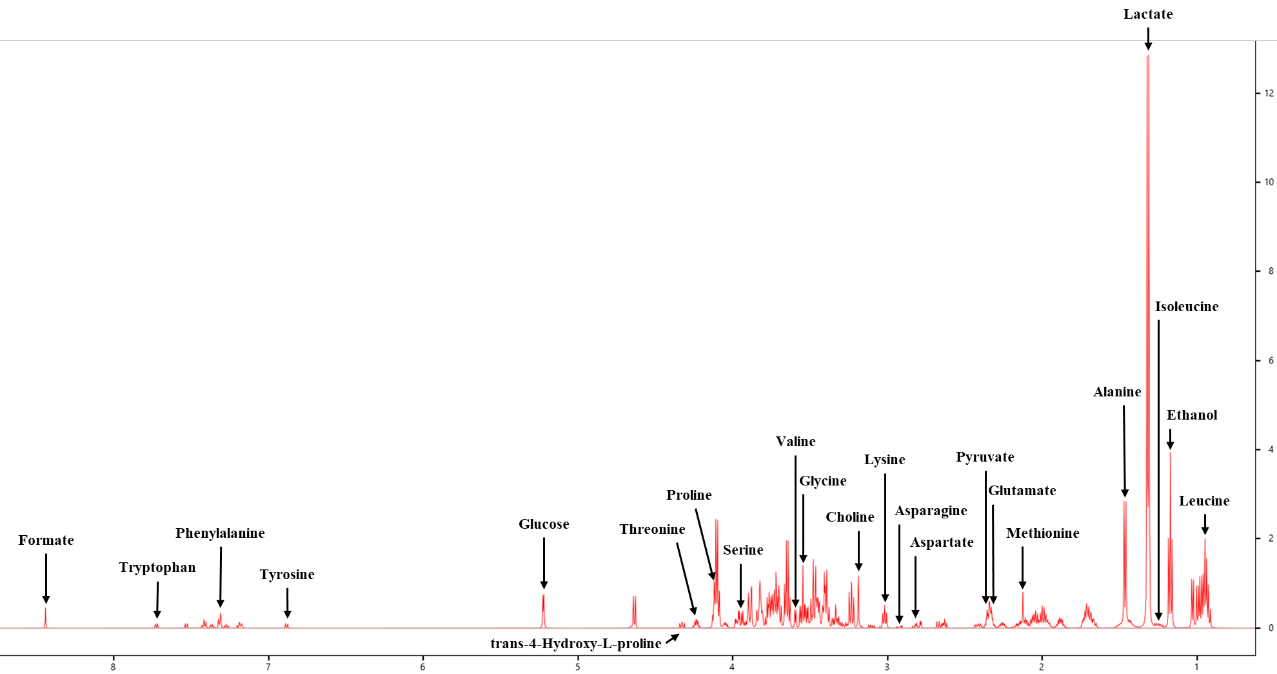

(**z**) TubeSpin bioreactor cultivation 3 of CHO K1-HERC cells – rep 3

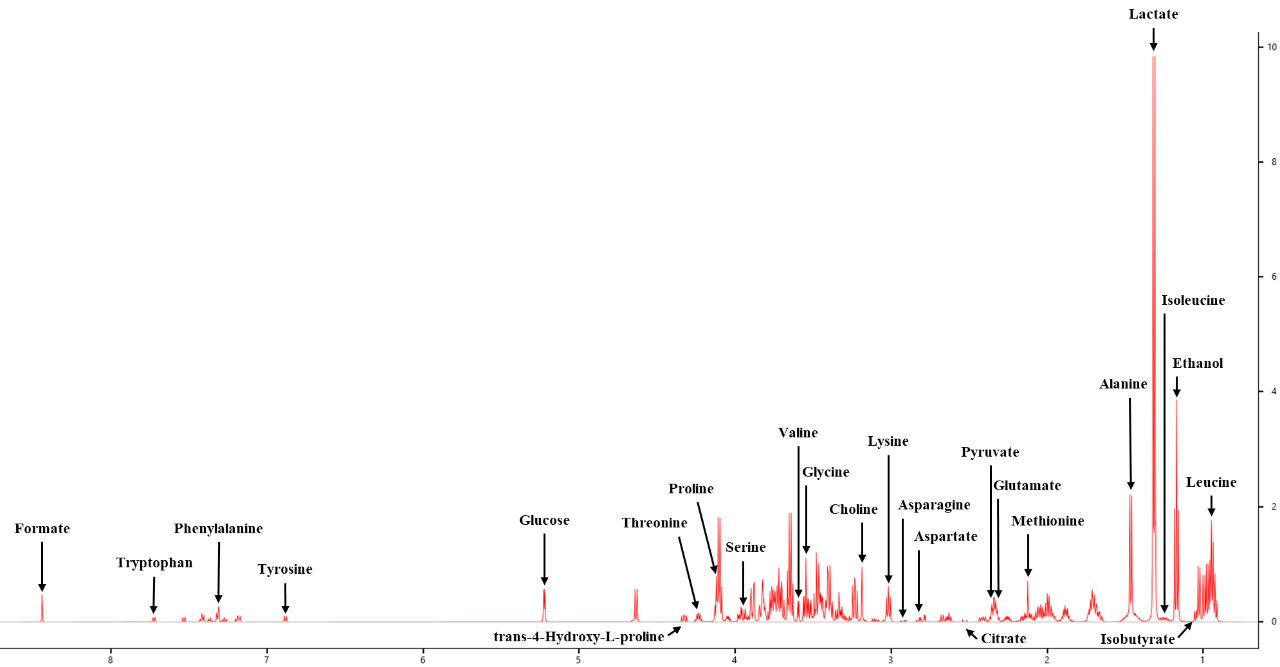

**Figure S1**. The NMR spectra of CD CHO culture medium **(a)**, feed medium **(b)**, RTMet of CHO K1-HERC cells at Day 1 **(c)**, Day 1 **(d)**, Day 3 **(e)**, Day 5 **(f)**, Day 7 **(g)** and Day 8 **(h)**, TubeSpin bioreactor culture of CHO K1 cells, three cell cultures have been performed, with each cell culture being analysed triplicated **(i** – **q)**, TubeSpin bioreactor culture of CHO K1-HERC cells, three cell cultures have been performed, with each cell culture being analysed triplicated **(r** – **z)**.

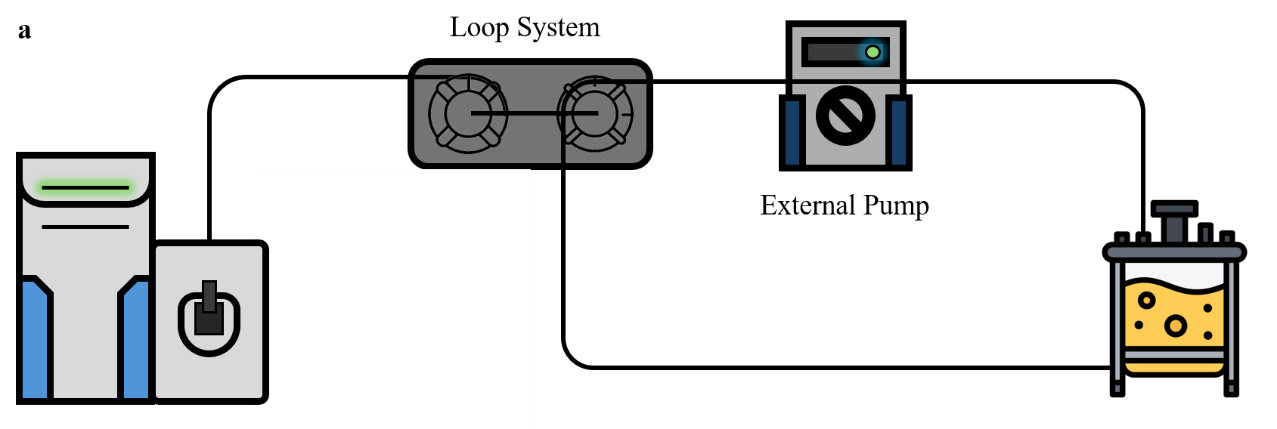

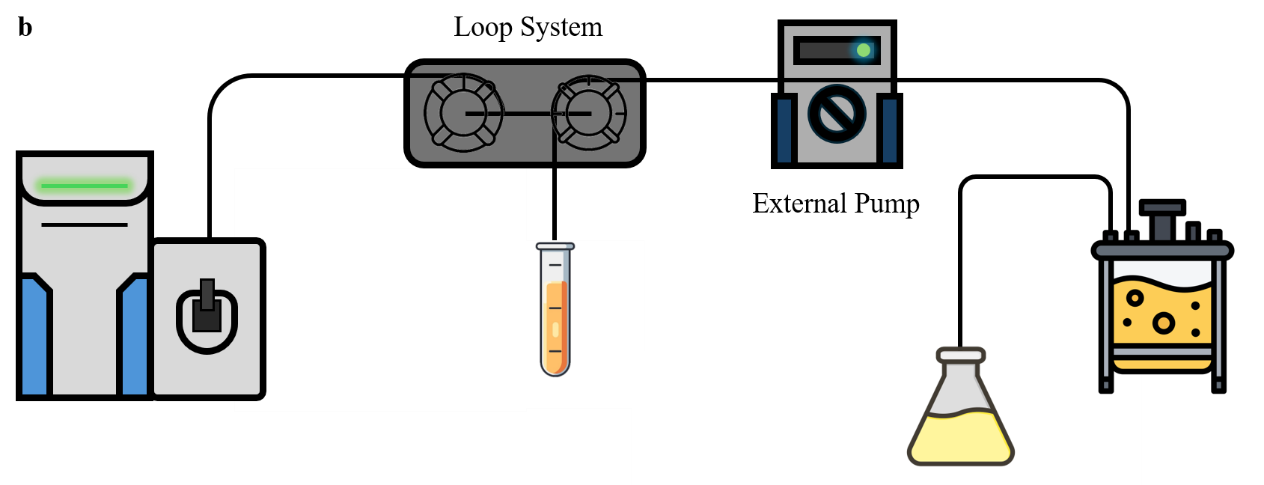

**Figure S2**. The settings of batch cultivation (**a**) and continuous cultivation (**b**).

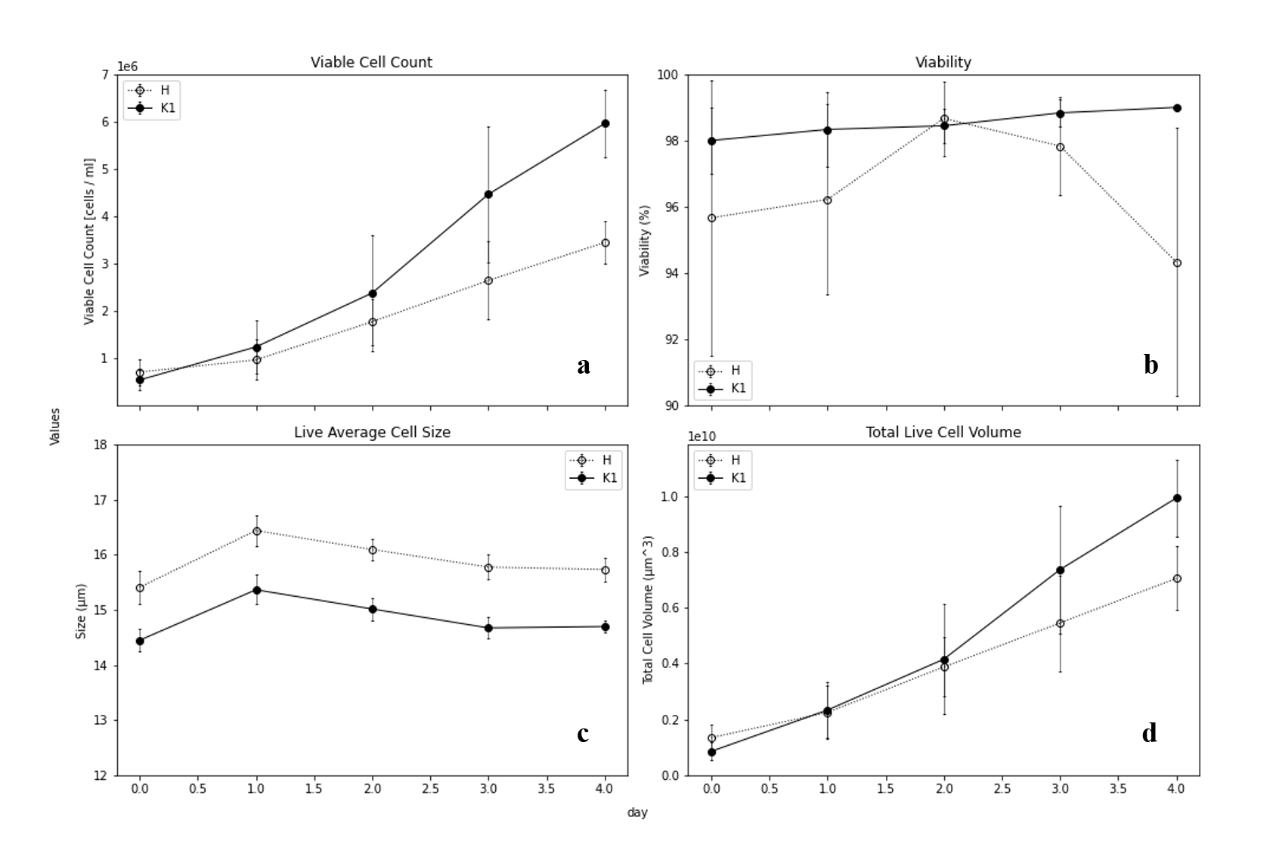

**Figure S3**. Viable cell count (**a**), viability (**b**) average cell size (**c**) and total live cell volume in µm^3^ cell volume per ml culture (**d**) measured with the growth of CHO K1 (solid line) and CHO K1-HERC (dotted line) cell lines in CD OptiCHO^TM^ medium.

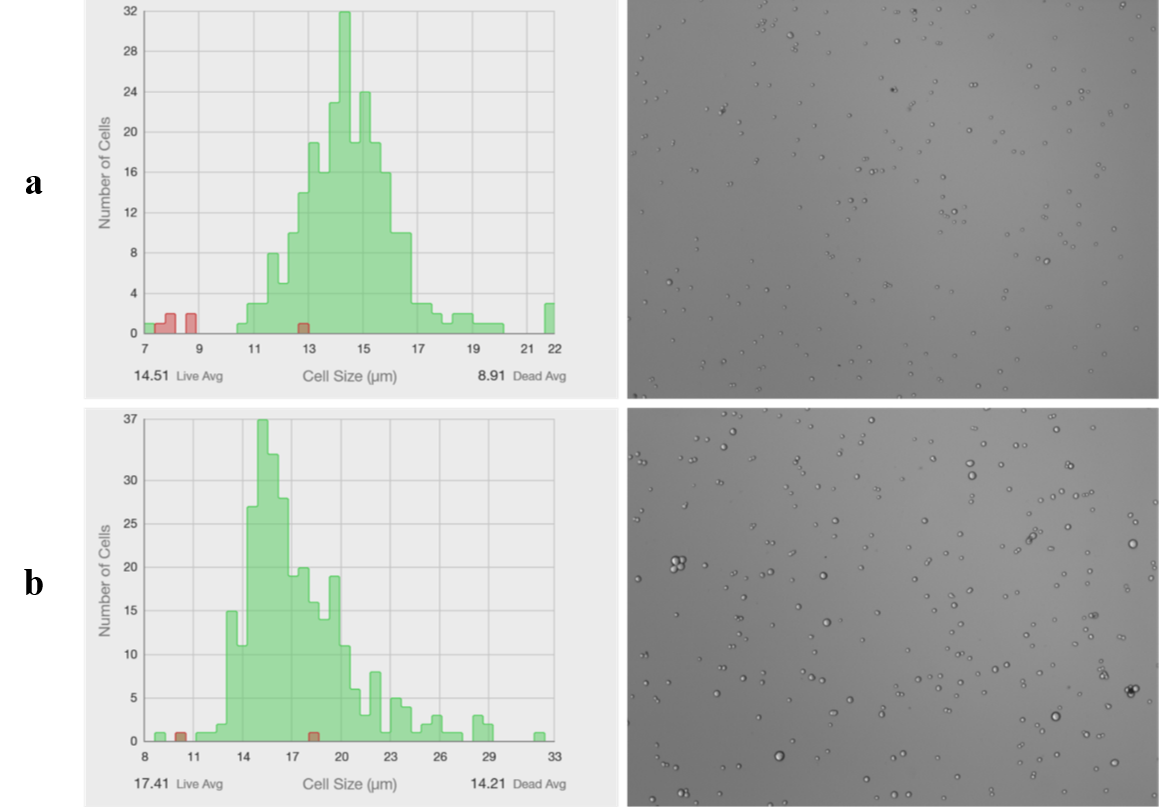

**Figure S4**. The morphology of CHO K1 cells **(a)** and CHO K1-HERC cells **(b)**.

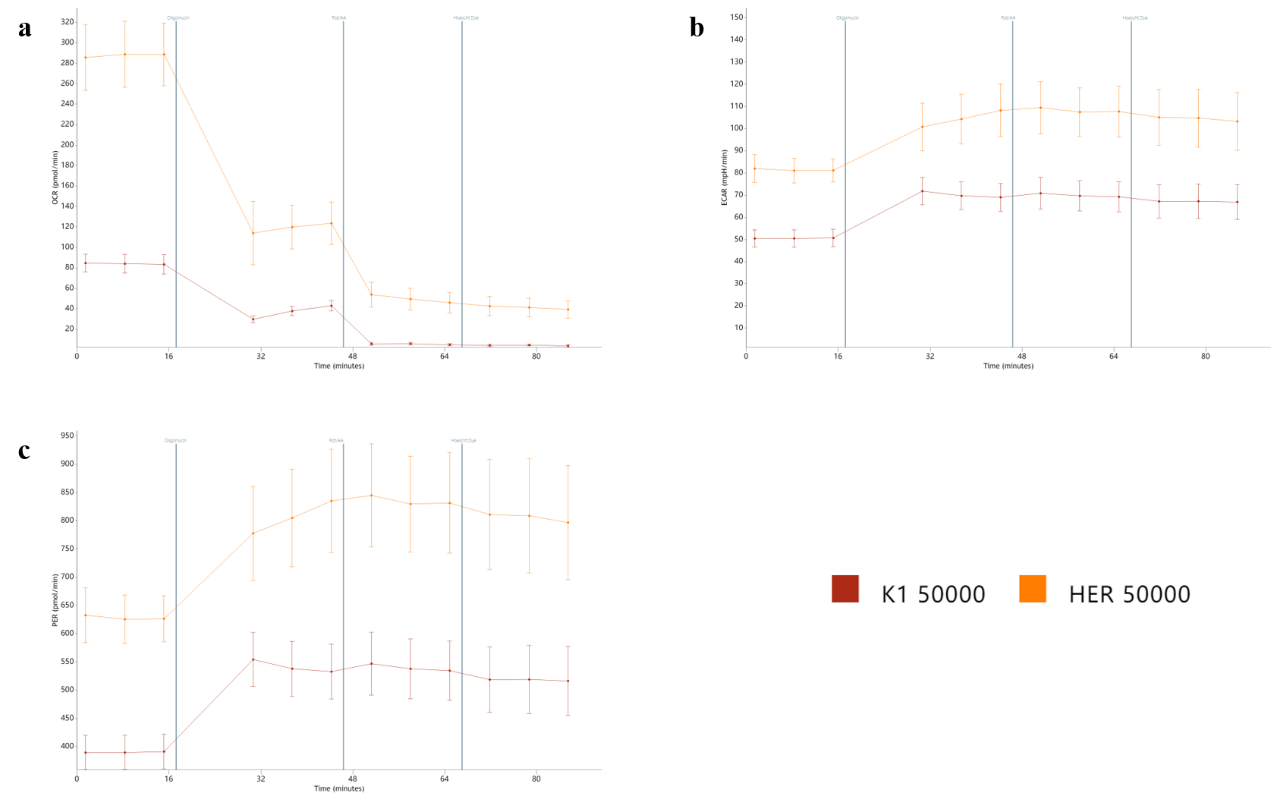

**Figure S5**. Seahorse data of both CHO K1 and CHO K1-HERC cells at the inoculation concentration of 50000 cells. The oxygen consumption rate (OCR) (**a**), extracellular acidification rate (ECAR) (**b**), and proton efflux rate (PER) (**c**) were monitored using Agilent Seahorse XF kits. OCR, ECAR and PER were monitored using an Agilent Seahorse XF. The OCR of both CHO K1 and CHO K1-HERC cells dropped approximately 50% when the oligomycin and rotenone/antimycin A (Rot/AA) were injected. As oligomycin inhibits mitochondrial ATP synthesis, which results in a decrease in OCR, allowing the mitoATP Production Rate to be quantified. While Rot/AA inhibits mitochondrial respiration, which allows accounting for mitochondrial-associated acidification. CHO K1-HERC cells showed twice higher OCR compared with CHO K1 cells.

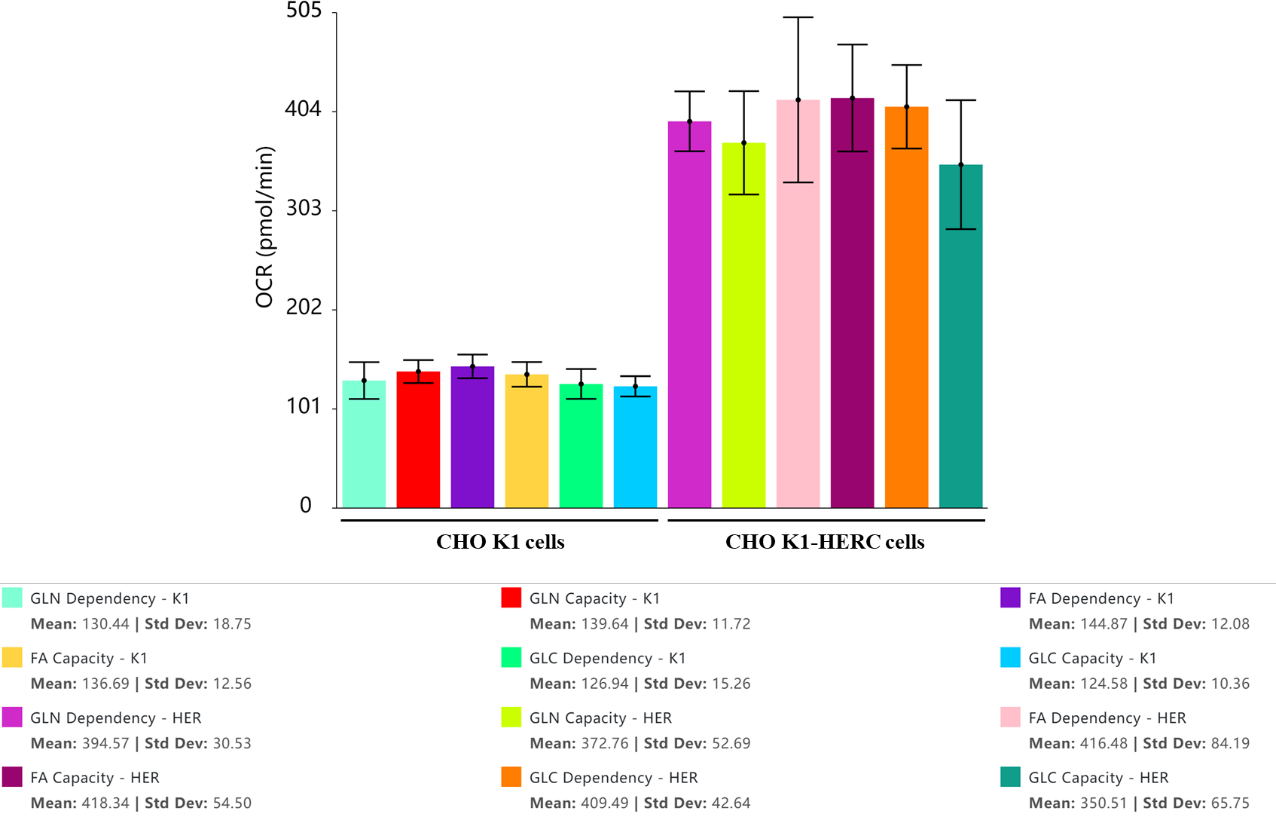

**Figure S6**. Seahorse data of both CHO K1 and CHO K1-HERC cells. The OCR results were observed in glutamine (GLN), glucose (GLC) and fat acid (FA) dependency and capacity assays. Dependency assays showed that the OCR of CHO K1-HERC cells showed three times higher in glutamine (GLN), glucose (GLC) and fatty acid (FA) than those in CHO K1 cells. This might be because after transfection of Herceptin-contained plasmid, the production of Herceptin in CHO K1-HERC led to an increased demand for oxygen.

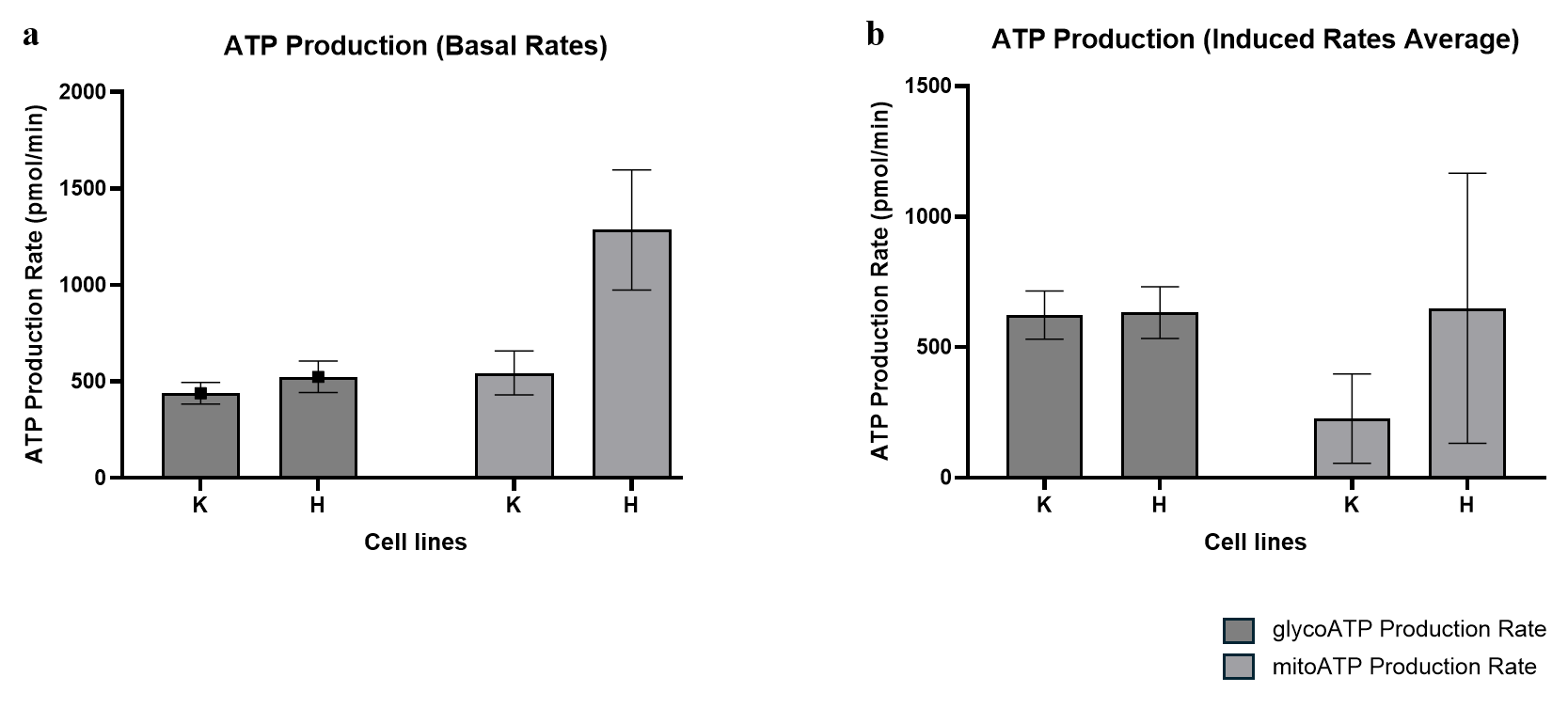

**Figure S7**. The basal rates of ATP production rate (**a**) and the induced ATP production rates average (**b**) of CHO K1 and CHO K1-HERC cells at the inoculation concentration of 50000 cells were measured using Agilent Seahorse XF kits. With the use of ATP synthase inhibitor, oligomycin, similar glycoATP production rates were found in both CHO K1 and CHO K1-HERC cells. However,

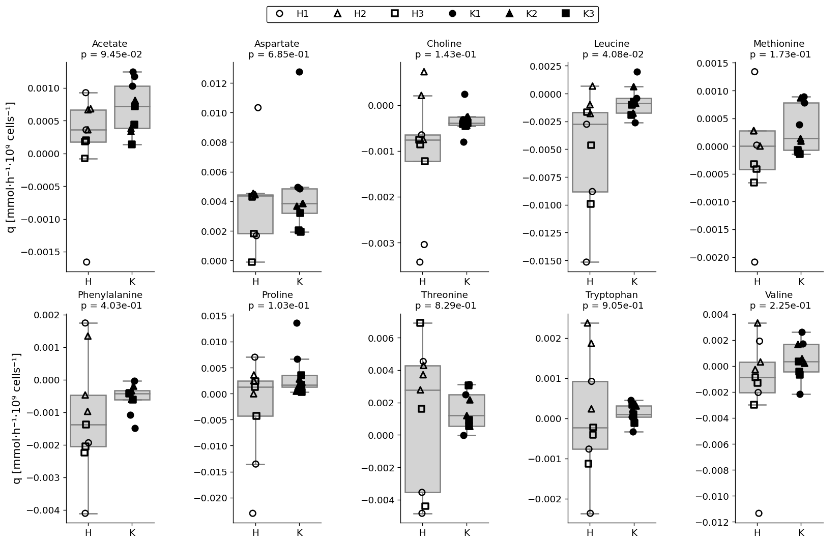

**Figure S8**. Metabolites measured via NMR showed no significant (P ≥ 0.05) difference between CHO K1 and HO K1-HERC cell lines, including acetate, aspartate, choline, leucine, methionine, phenylalanine, proline, threonine, tryptophan or valine.

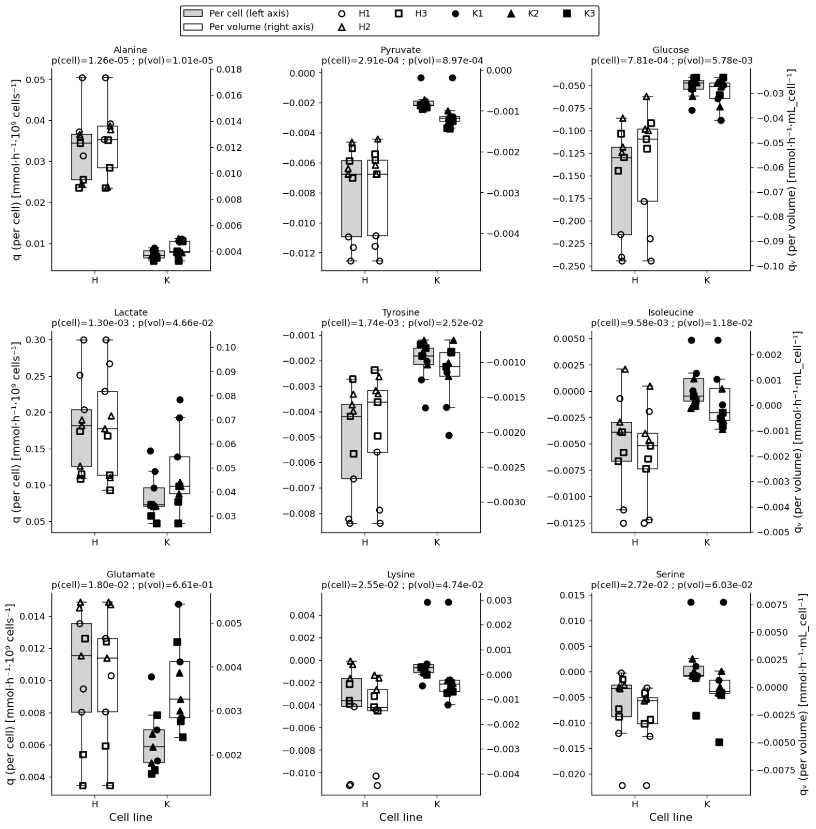

**Figure S9**. NMR measurements showed the metabolomic difference between different cell numbers (grey-filled box plot) and cell volumes (white-filled box plot) of CHO K1 and CHO K1-HERC cells.

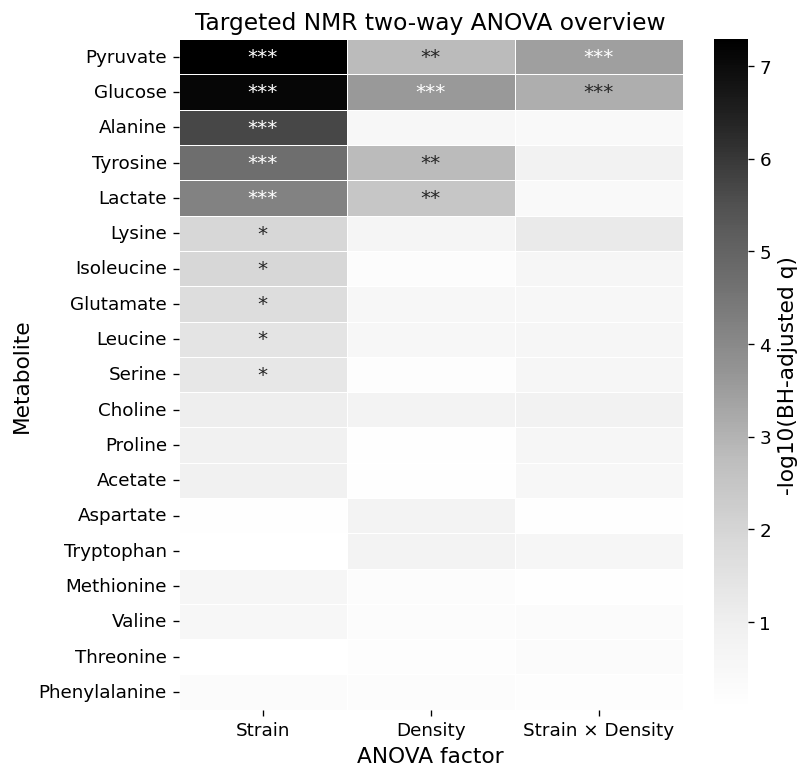

**Figure S10.** Heatmap summarising the results of a two-way ANOVA assessing the effects of cell line (strain), inoculation cell concentration (density), and their interaction. Statistical significance is shown as Benjamini-Hochberg false discovery rate (FDR)-adjusted q-values.

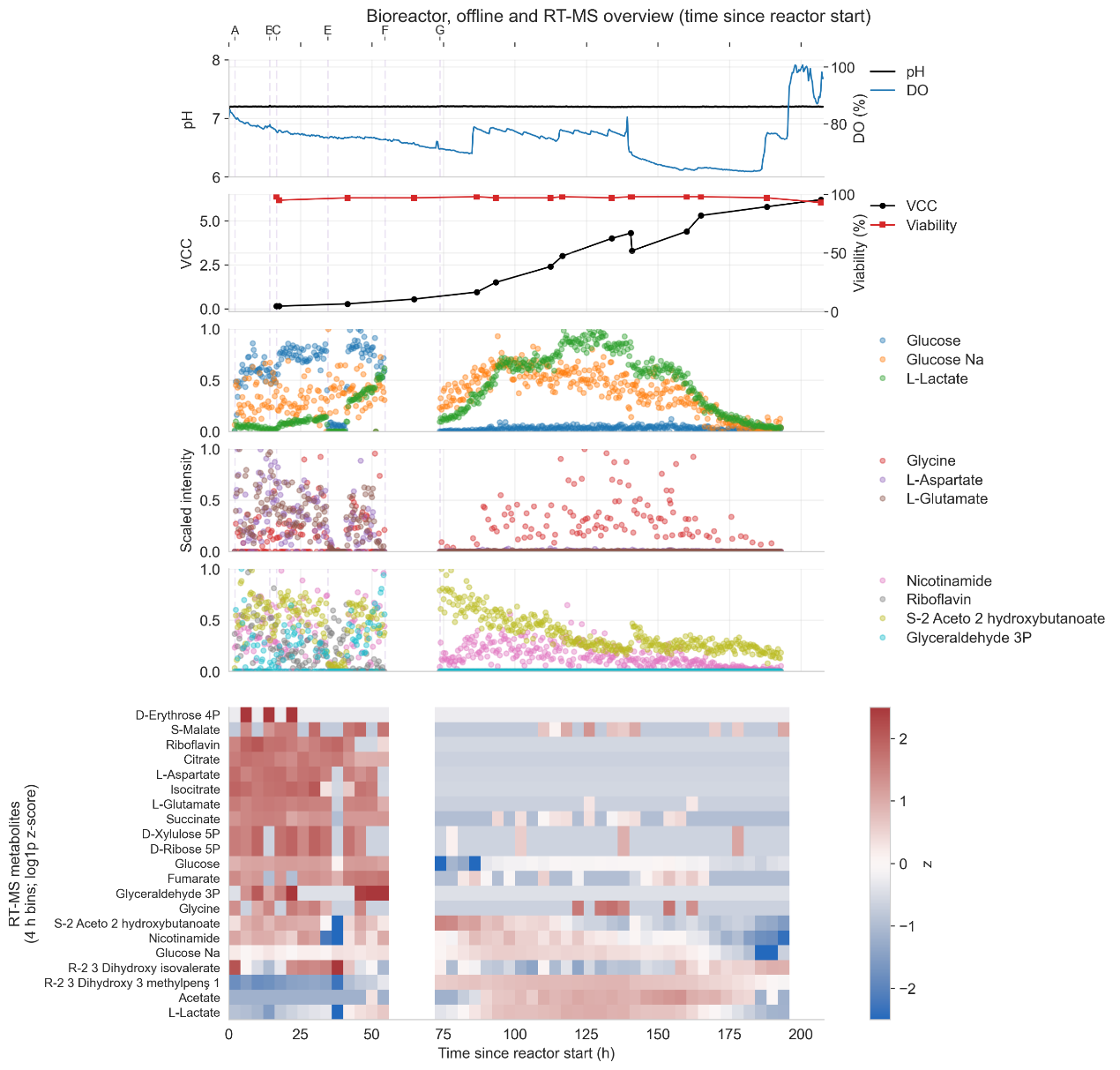

**Figure S11**. Overview of the CHO K1 bioreactor batch cultivation including RTMet. Offline samples were taken twice a day during the whole bioreactor culture to monitor the viable cell count and cell viability and track the process conditions.

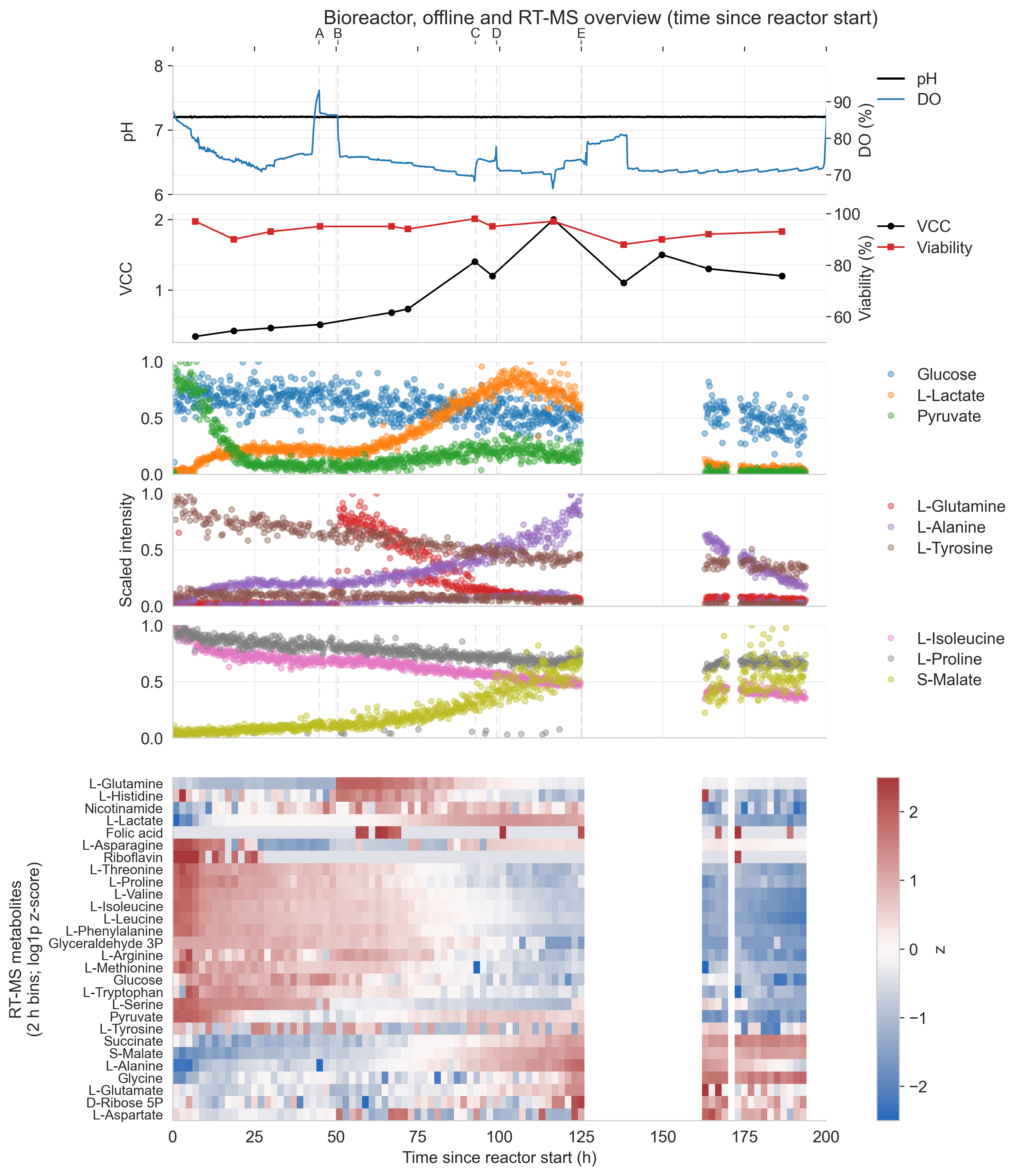

**Figure S12**. Overview of the CHO K1-HERC bioreactor batch cultivation including RTMet. Offline samples were taken twice a day during the whole bioreactor culture to monitor the viable cell count and cell viability and track the process conditions.

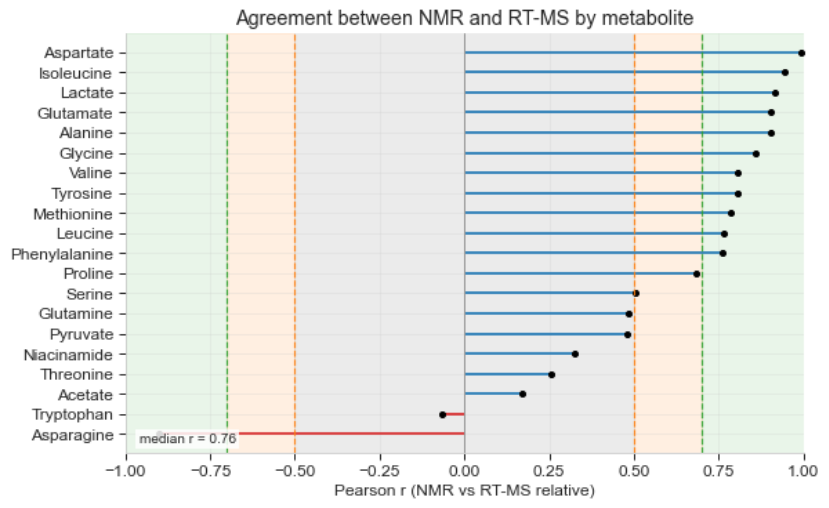

**Figure S13**.  Pearson correlations between NMR concentrations and RTMet relative levels summarised per metabolite of the data of the described continuous culture. Dashed lines indicate heuristic thresholds for decent (∣*r*∣ ≥ 0.5, ∣*r*∣ ≥ 0.5) and strong (∣*r*∣ ≥ 0.7, ∣*r*∣ ≥ 0.7) concordance.

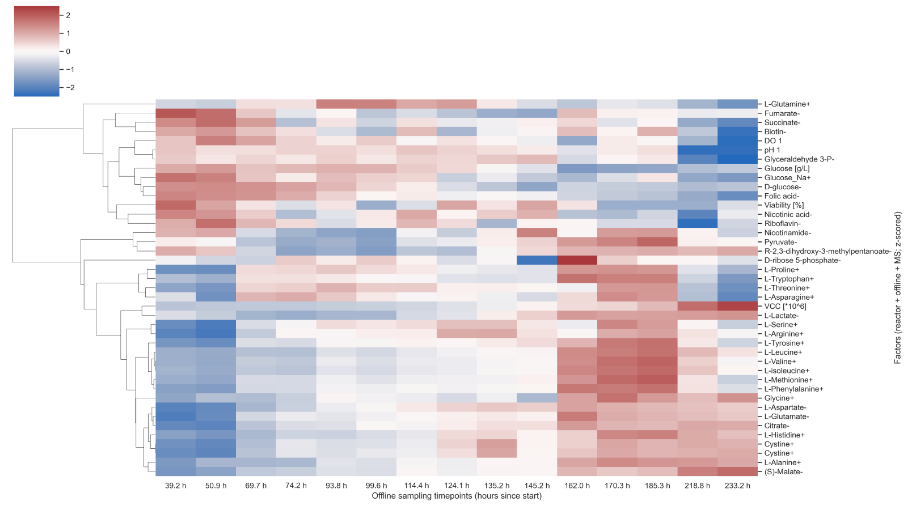

**Figure S14.** Hierarchical Clustered heatmap analysis presents the correlation between metabolite concentrations and typical bioprocess parameters (DO, pH) in the continuous culture using CHO K1-HERC cells.
